# A standardized multi-species lysine lactylome for leakage-aware benchmarking of lactylation site predictors

**DOI:** 10.64898/2026.12.23.776300

**Authors:** Yiqi Li, Yueyao Wu, Yizhi Zhang, Tao Yang, Kailin Tang, Jing Zhang, Menghuan Zhang

**Affiliations:** State Key Laboratory of Cardiovascular Diseases and Medical Innovation Center, Institute for Regenerative Medicine, Department of Neurosurgery, Shanghai East Hospital, Shanghai Key Laboratory of Signaling and Disease Research, Frontier Science Center for Stem Cell Research, School of Life Sciences and Technology, Tongji University, Shanghai, 200092, China; Cancer Center, School of Medicine, Tongji University, Shanghai, 200092, China

**Keywords:** Lysine lactylation, Post-translational modification, Proteomics, Mass spectrometry, Machine learning, Benchmarking

## Abstract

Lysine lactylation links cellular metabolism to protein regulation, but evaluation of lactylation site predictors remains complicated by heterogeneous datasets, background definitions, sequence context and data-splitting strategies. We constructed KlaAtlas by uniformly reprocessing 44 public lactylation-enriched mass spectrometry datasets comprising 438 raw files from 12 species. KlaAtlas contains 48,744 sites from 11,767 proteins and shows that the experimentally observed lactylome remains incompletely sampled. Targeted parallel reaction monitoring supported 21 of 40 selected sites. We evaluated seven published predictors using KlaAtlas. Models trained on their original datasets showed reduced performance when tested directly on KlaAtlas, whereas retraining on the standardized benchmark improved performance across all seven models. Sequence similarity-based splitting generally reduced performance relative to protein-level splitting, and alternative background definitions substantially affected measured performance. Performance also varied with sequence context and species. Position-level attribution showed concordance between learned sequence preferences and experimentally observed lactylation motifs. Evaluation on four independent data-independent acquisition lactylome datasets showed that the predictive signal learned from KlaAtlas was retained beyond the model-development data. KlaAtlas provides a mass spectrometry-supported multi-species resource and a reproducible framework for evaluating lactylation site predictors while accounting for data leakage, background construction and species context.

## Introduction

Lysine lactylation (Kla) is a metabolite-derived post-translational modification linked to cellular lactate metabolism and protein regulation [1]. Initially identified on histones, Kla has since been detected on numerous non-histone proteins in mammalian cells and bacteria, indicating that lactylation is not confined to chromatin-associated regulation [1–3]. Studies have implicated Kla in transcriptional regulation, metabolic adaptation, cell-state regulation and disease progression [1, 4–7]. Because these biological effects are associated with modification of specific lysine residues, reliable site identification is important for defining the lactylome and prioritizing sites for subsequent functional investigation.

Mass spectrometry-based proteomics, particularly lactylation-enriched liquid chromatography–tandem mass spectrometry (LC–MS/MS), is the principal approach for proteome-wide identification of Kla sites [2, 4, 8–10]. However, the observed lactylome remains incomplete. Site detection depends on enrichment efficiency, sample preparation, instrument sensitivity and acquisition depth, peptide detectability, and data-analysis procedures [8–10]. Lactylation is also strongly context dependent, with site-level detection varying across tissues, cell states, disease settings and experimental perturbations [4–7]. The growing number of publicly available Kla-enriched MS/MS datasets provides an opportunity to expand the MS-supported lactylome. Direct integration of published site lists is difficult, however, because individual studies have used different search engines, protein databases, modification settings, localization criteria and quality-control thresholds. Reprocessing the underlying raw data under a common analytical framework can reduce these sources of technical variation and provide a more consistent basis for downstream analysis.

Computational prediction offers a complementary way to prioritize candidate Kla sites. Several predictors have been developed using few-shot learning, handcrafted sequence features, deep learning, automated machine learning, structural information, hybrid representations and protein language models [11–18]. Their reported performance is difficult to compare directly because the underlying datasets differ in species composition, positive-site coverage, background construction, sequence-window length, feature representation, data partitioning and evaluation metrics [11–18]. Background definition is particularly important. Lysines without detected Kla are commonly used as background samples even though lack of detection does not establish the biological absence of lactylation. Predictor performance can therefore depend substantially on how the benchmark dataset is constructed, in addition to the model architecture itself.

Information leakage presents a further challenge for residue-level post-translational modification prediction. Multiple lysine sites from the same protein may be distributed across training and test sets, and highly similar local sequence regions can also occur in different data partitions. Such overlap can introduce sequence redundancy and lead to optimistic estimates of generalization [19–21]. Most published Kla predictors have been evaluated primarily on datasets constructed within their respective studies [11–18], and their performance on independently reprocessed MS-derived data under explicit leakage-control settings remains less well characterized. These issues make a common benchmark with explicit control of protein overlap and local sequence similarity important for comparing Kla site predictors more rigorously.

In this study, we uniformly reprocessed public Kla-enriched MS/MS datasets to construct KlaAtlas, a quality-controlled multi-species resource of MS-supported Kla sites. We used KlaAtlas to establish protein-level and sequence similarity-based benchmarks and evaluated seven published Kla site predictors by both direct external testing and standardized retraining. We further examined how background definition, sequence context and species composition affect measured performance and cross-species transfer. Parallel reaction monitoring (PRM) provided additional MS support for selected KlaAtlas sites, and position-level attribution was used to compare model-derived sequence preferences with experimentally observed Kla motifs. Four independent data-independent acquisition (DIA) lactylome datasets were used for external evaluation. KlaAtlas thus provides a standardized MS-supported resource for Kla research and a benchmark for evaluating site predictors under different data-splitting, background and species settings.

## Results

### A standardized multi-species KlaAtlas resource enables leakage-aware benchmarking

To provide a common basis for Kla site analysis and predictor evaluation, we uniformly reprocessed publicly available Kla-enriched MS/MS datasets to construct KlaAtlas (Figure 1). Instead of combining published site lists generated under different search and quality-control settings, we reanalyzed the raw data using a unified MaxQuant workflow and common filtering criteria. Reidentified sites were linked to supporting MS evidence and dataset-level metadata and made available for query and download through the KlaAtlas website (https://compbiozhanglab.com/klaatlas/).

**Figure 1.**
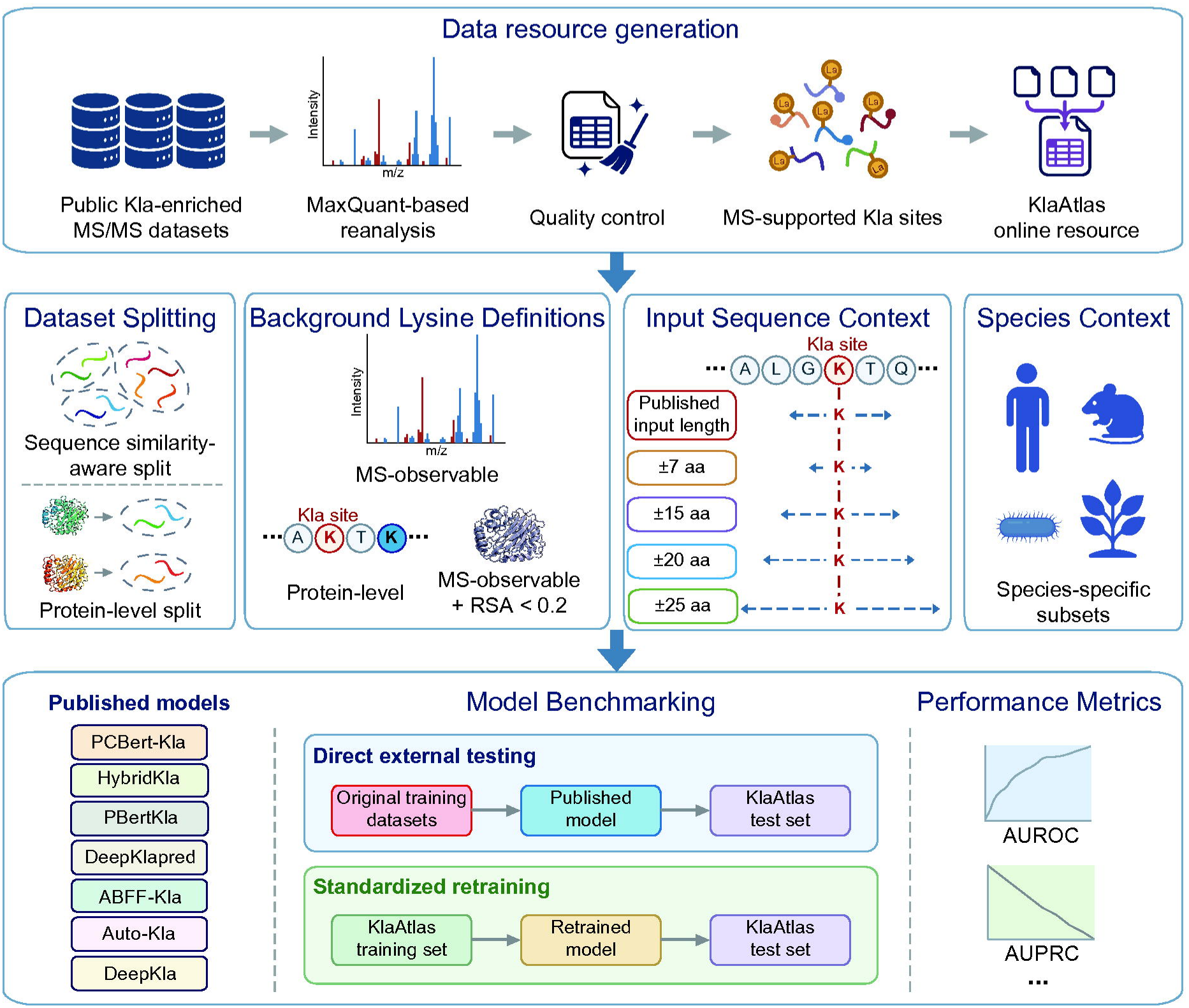
**Overview of KlaAtlas construction and benchmark design**. Public Kla-enriched MS/MS datasets were reprocessed using a common MaxQuant workflow and quality-control criteria to construct KlaAtlas. Benchmark datasets were generated using protein-level and sequence similarity-based splits. The effects of background definition, input sequence context and species composition were evaluated using MS-observable, protein-level and structurally buried MS-observable lysines, different lysine-centered sequence lengths, and species-specific datasets. Seven published Kla site predictors were tested in two settings: direct external evaluation of models trained on their original datasets and retraining using KlaAtlas training and validation data. Model performance was evaluated using AUROC and AUPRC. **Alt text:** Schematic overview of KlaAtlas construction and benchmarking, including standardized reanalysis of public Kla-enriched MS/MS datasets, benchmark data splitting, background definitions, sequence-context settings, species-specific analyses, and evaluation of seven Kla site predictors.

KlaAtlas was used to generate both multi-species and species-specific benchmark datasets. To reduce information leakage from protein overlap and local sequence redundancy, we applied two complementary partitioning strategies [19–21]. For the protein-level split, all lysine-centered samples from the same protein were assigned to the same training, validation or test subset. For the sequence similarity-based split, highly similar lysine-centered windows were grouped before partitioning to reduce sequence redundancy across subsets.

The benchmark was further used to examine several factors that can affect measured performance. The principal analysis used MS-observable lysines within experimentally detected peptides as background, with alternative background definitions evaluated in sensitivity analyses. We also compared different lysine-centered sequence lengths and constructed species-specific datasets to assess the effects of sequence context and species composition.

Seven published Kla site predictors were evaluated in two settings. First, models trained on their original datasets were tested directly on a held-out KlaAtlas test set. Second, the same model architectures were retrained using KlaAtlas training and validation data and evaluated on the corresponding held-out test set.

### Standardized MS reanalysis establishes KlaAtlas as a multi-species resource

We reanalyzed 44 public Kla-enriched MS/MS datasets comprising 438 raw files from 12 species (Figure 2A). Using a common MaxQuant workflow and a localization probability cutoff of ≥0.75, 48,744 Kla sites from 11,767 proteins were retained. Human accounted for the largest proportion of sites (28,029; 57.5%), followed by mouse (9,567) and rat (4,363) (Supplementary Fig. S1A). Because routine MS/MS cannot distinguish D- from L-lactyllysine, these sites were treated as stereochemically unresolved Kla assignments [22]. Dataset-level information, including sample category, biological condition, Kla enrichment method, MS platform, quantification strategy, number of raw files and identification depth, is provided in Supplementary Table S1.

**Figure 2.**
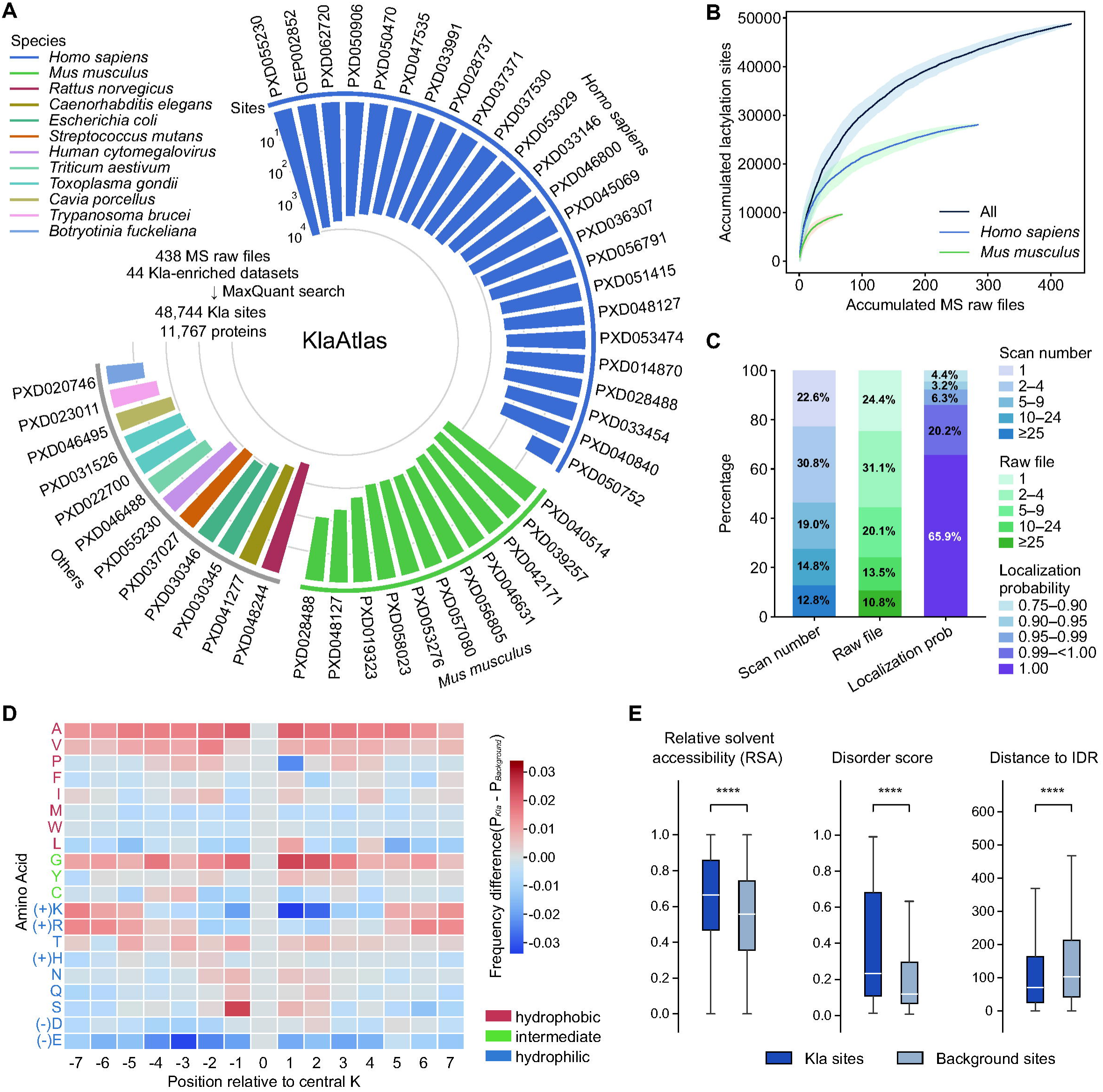
Overview and characteristics of the multi-species KlaAtlas resource. **(A)** Overview of the 44 public Kla-enriched MS/MS datasets included in KlaAtlas. A total of 438 raw MS files from 12 species were reprocessed, yielding 48,744 Kla sites from 11,767 proteins after filtering at a localization probability ≥0.75. Circular bars show the number of reidentified Kla sites in each dataset on a logarithmic scale, with colors indicating species. **(B)** Cumulative discovery of unique Kla sites with increasing numbers of MS raw files. Curves are shown for all datasets, *Homo sapiens* and *Mus musculus*. Raw-file order was randomly permuted 100 times. Lines and shaded regions represent the mean and standard deviation, respectively. **(C)** MS evidence and localization confidence of reidentified Kla sites. Stacked bars show the proportions of sites grouped by the number of supporting MS/MS scans, number of distinct supporting raw files and maximum localization probability. **(D)** Local sequence preferences of human Kla sites. The heatmap shows differences in amino-acid frequency between Kla sites and protein-matched background lysines at positions within ±7 residues of the target lysine. Positive and negative values indicate enrichment and depletion, respectively. Amino acids are grouped by physicochemical properties. **(E)** Structural accessibility and disorder-related features of human Kla sites and protein-matched background lysines. Box plots show relative solvent accessibility (RSA), residue-level disorder score and sequence distance to the nearest predicted intrinsically disordered region (IDR). Comparisons were performed using the Mann–Whitney U test followed by Benjamini–Hochberg correction. ****, adjusted *P* < 0.0001. **Alt text:** Multi-panel overview of KlaAtlas showing species and dataset composition, cumulative Kla site discovery, MS evidence and localization confidence, local sequence preferences, and structural and disorder-related features of human Kla sites compared with background lysines.

The cumulative number of Kla sites continued to increase as additional raw files were included and did not reach a clear plateau (Figure 2B). Most sites were supported by multiple MS/MS scans or detected in more than one raw file. Localization confidence was also high: 95.6% of sites had a maximum localization probability ≥0.90 and 86.1% reached ≥0.99 (Figure 2C). Of the 23,984 sites reported in HybridKla [16], 14,659 were also present in KlaAtlas, whereas 34,085 KlaAtlas sites were absent from HybridKla (Supplementary Fig. S1B). Gene Ontology enrichment of human KlaAtlas proteins highlighted processes related to RNA processing and splicing, translation and ribosome biogenesis, chromatin and nuclear organization, DNA replication and repair, proteostasis, and metabolism (Supplementary Fig. S1C and Table S2).

Human Kla sites also differed from protein-matched background lysines in local sequence and structural properties. Alanine and glycine were enriched at several positions surrounding the modified lysine (Figure 2D). Kla sites showed higher solvent accessibility and disorder scores and were located closer to predicted intrinsically disordered regions than background lysines (Figure 2E). Similar differences were observed for neighborhood-level accessibility and disorder measures (Supplementary Fig. S2A). Sequence preferences were relatively similar among human, mouse and rat, whereas greater variation was observed among the other species (Supplementary Fig. S2B–C).

Orthology-based site mapping was used to compare Kla occurrence among human, mouse and rat. Among 26,872 orthology-linked lysine positions with Kla evidence, 6,314 were observed as Kla in at least two species, including 1,663 in all three species. After peptide-level MS observability and site-mapping confidence were taken into account, 696, 69 and 94 sites were classified as currently human-, mouse- and rat-restricted observations, respectively. Another 19,699 sites could not be evaluated across all comparison species because the corresponding lysine position lacked sufficient mapping or MS observability (Supplementary Fig. S2D and Table S3). Kla detection and peptide-level MS observability were also summarized across available human and mouse tissue and sample datasets as Kla-observed, MS-observable but Kla-undetected, or non-evaluable contexts (Supplementary Table S3).

Human Kla sites frequently coincided with other lysine acylations, particularly acetylation (Supplementary Fig. S2E–F and Table S4). Of the human Kla sites, 42.1% were currently annotated only with Kla, while 31.4%, 17.3% and 9.2% were annotated with two, three or at least four acylation types, respectively. Within-protein permutation analysis showed that same-site overlaps with Kac, Ksucc, Kcr and Kmal exceeded random expectation, with fold enrichments of 1.61, 1.74, 1.88 and 1.97, respectively (empirical P ≤ 1.0 × 10^-4^ for all comparisons; Table S4). The continued increase in cumulative site discovery, together with the large number of orthologous positions lacking comparable MS coverage, indicates that the experimentally observed lactylome remains incompletely sampled.

### Targeted PRM provides independent MS support for selected KlaAtlas sites

To independently assess selected KlaAtlas sites using targeted mass spectrometry, we performed parallel reaction monitoring (PRM) in HEK293T cells. Candidate sites were selected from HEK293T Kla datasets in KlaAtlas based on prior MS evidence, peptide suitability, localization confidence and unambiguous site mapping, followed by PRM-priority scoring and manual review (Supplementary Fig. S3A and Supplementary Table S5). Forty sites were selected, including 25 reference candidates and 15 KlaAtlas-specific candidates.

Of the 40 targeted sites, 21 sites from 18 proteins met the PRM support criteria, corresponding to an overall support rate of 52.5% and 98 supporting fragment-ion signals (Figure 3A and Supplementary Table S5). Evidence was obtained for 19 of 25 reference candidates (76.0%) and 2 of 15 KlaAtlas-specific candidates (13.3%) (Figure 3B). The two KlaAtlas-specific sites were NCL K9 and ESF1 K800. Sites not supported under the current PRM conditions were not treated as negative, because targeted detection also depends on peptide abundance and analytical characteristics.

**Figure 3.**
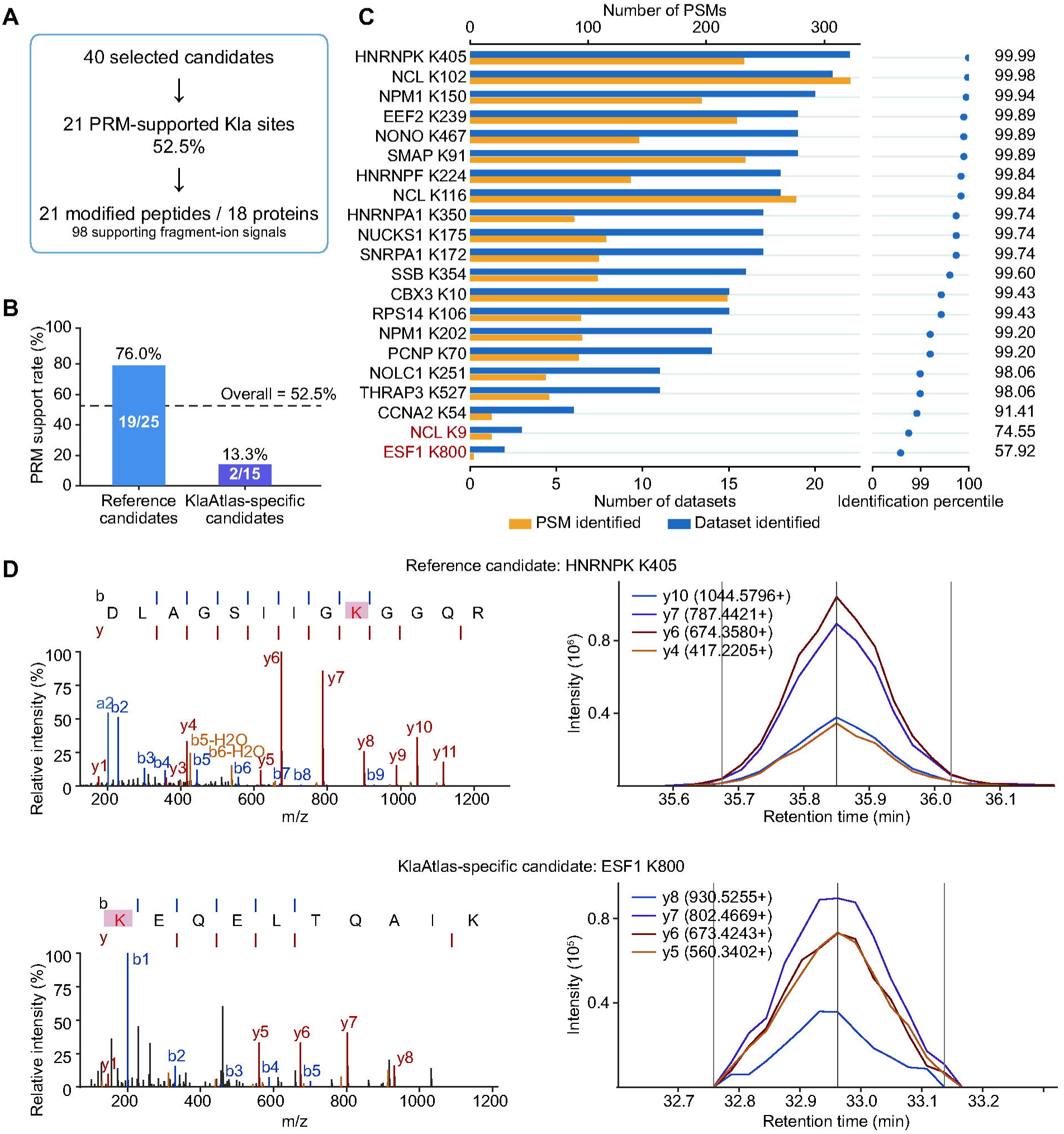
Targeted PRM provides independent MS support for selected KlaAtlas sites. **(A)** Summary of the targeted PRM analysis. Forty candidate Kla sites were selected, and 21 sites from 18 proteins were supported by PRM. A total of 98 supporting fragment-ion signals were detected. **(B)** PRM support rates for reference and KlaAtlas-specific candidates. PRM support was obtained for 19 of 25 reference candidates and 2 of 15 KlaAtlas-specific candidates. The dashed line indicates the overall support rate of 52.5%. Reference candidates were present in the pooled positive-site collections used by the seven published predictors, whereas KlaAtlas-specific candidates were absent from these collections. **(C)** Prior MS identification support for the 21 PRM-supported sites in KlaAtlas. Horizontal bars show the numbers of supporting PSMs and datasets, and dots indicate the identification-support percentile within KlaAtlas. The two KlaAtlas-specific sites, NCL K9 and ESF1 K800, are highlighted. **(D)** Representative targeted-MS evidence for the reference site HNRNPK K405 and the KlaAtlas-specific site ESF1 K800. Annotated MS/MS spectra show fragment ions supporting localization of the modified lysine. Extracted product-ion chromatograms show co-elution of the monitored transitions around the target retention time. **Alt text:** Summary of targeted PRM analysis of selected KlaAtlas sites, including PRM support rates for reference and KlaAtlas-specific candidates, prior MS identification evidence for the supported sites, and representative spectra and chromatograms for HNRNPK K405 and ESF1 K800.

The 21 PRM-supported sites spanned a broad range of prior identification evidence in KlaAtlas (Figure 3C). Most reference sites recurred across multiple PSMs and datasets and ranked near the upper end of the KlaAtlas identification-support distribution. By comparison, NCL K9 and ESF1 K800 showed more limited prior recurrence, ranking at the 74.55th and 57.92nd identification percentiles, respectively. Thus, targeted PRM evidence was not confined to the most frequently observed KlaAtlas sites.

Representative PRM data are shown for the reference site HNRNPK K405 and the KlaAtlas-specific site ESF1 K800 (Figure 3D). For both peptides, site-informative fragment ions supported localization of the lactylated lysine, while the monitored product-ion transitions showed concordant chromatographic elution around the target retention time. These data provide targeted-MS support for HNRNPK K405, a recurrent reference site, and ESF1 K800, a KlaAtlas-specific site identified through standardized reanalysis.

The biological contexts of the 21 PRM-supported sites were also examined across additional Kla datasets (Supplementary Fig. S3B). Their Kla signals varied across hypoxia, tumor-related comparisons, HCMV infection, metabolic perturbations and gene-perturbation experiments. For example, NPM1 K150 and K202 showed increased Kla signals at multiple time points after HCMV infection, whereas NUCKS1 K175 and PCNP K70 showed decreases in the same experimental series [23]. These comparisons provide biological context for the PRM-supported sites but do not establish site-specific functional effects.

### Existing Kla predictors show reduced performance on the KlaAtlas benchmark

Seven published Kla site predictors were first evaluated through model reproduction and external testing [12–18]. Species composition was examined across the benchmark partitions (Supplementary Fig. S4A). Benchmark definitions, sample composition and detailed performance metrics were summarized separately (Supplementary Table S6), together with model implementation settings (Supplementary Table S7). Each predictor was reproduced using its original dataset and evaluated on the corresponding original test set as an implementation check. Performance remained generally high, with AUROC values of 0.81–0.98 and AUPRC values of 0.65–0.96 (Supplementary Fig. S4B).

Performance decreased when the original-data-trained models were applied directly to the held-out KlaAtlas test set (Figure 4A). AUROC ranged from 0.59 to 0.82 and AUPRC from 0.42 to 0.71. HybridKla and ABFF-Kla achieved the highest AUROC values (0.82), whereas DeepKlapred showed the lowest performance (AUROC = 0.59; AUPRC = 0.42). A separate class-balanced analysis restricted to KlaAtlas sites absent from the published model training datasets produced a similar ranking, with AUROC values of 0.57–0.82 and AUPRC values of 0.56–0.79 (Supplementary Fig. S4C). These results indicate that performance on the original test sets did not fully transfer to the independently reprocessed KlaAtlas benchmark.

**Figure 4.**
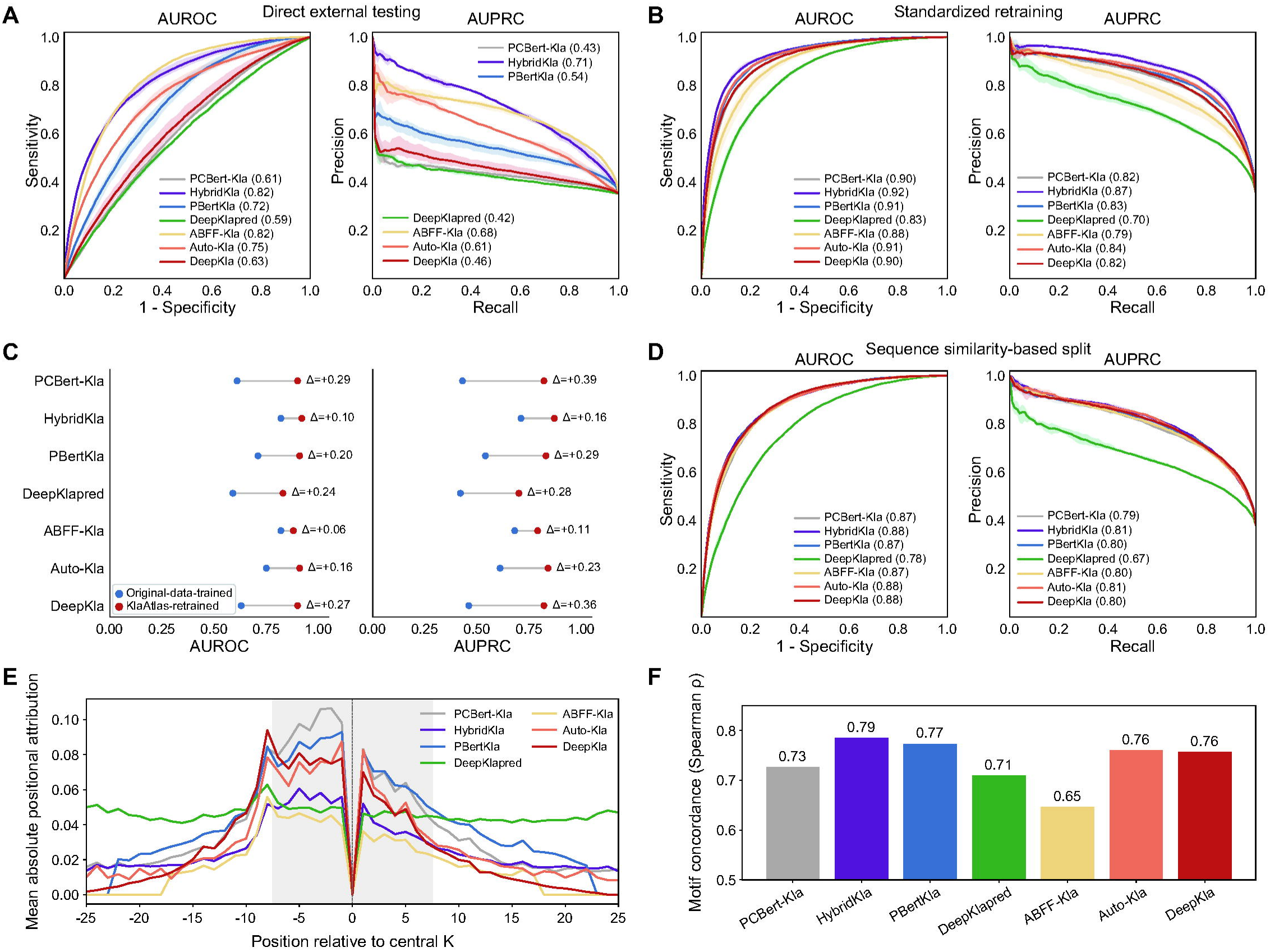
Benchmark performance and sequence attribution of seven Kla site predictors. **(A)** Direct external evaluation of models trained on their original datasets using the held-out KlaAtlas protein-level test set. ROC and precision–recall curves are shown for the seven predictors. **(B)** Performance after retraining the seven predictors using the KlaAtlas protein-level training and validation sets and evaluating them on the corresponding held-out test set. **(C)** Changes in AUROC and AUPRC between direct external evaluation and KlaAtlas retraining. Connected points show the mean performance of the original-data-trained and KlaAtlas-retrained models. Δ represents the KlaAtlas-retrained value minus the direct external value. **(D)** Performance of KlaAtlas-retrained models under the sequence similarity-based split. Lysine-centered 51-aa windows were clustered at 50% sequence identity, and samples from the same cluster were assigned to the same data subset. **(E)** Position-level interventional attribution profiles of the KlaAtlas-retrained models. Curves show the mean absolute positional attribution relative to the target lysine. The shaded region marks the ±7-residue window used for motif comparison. **(F)** Concordance between model-derived amino-acid preferences and the experimentally observed Kla motif. Spearman correlations were calculated between the model-specific signed attribution matrix and the experimental amino-acid frequency-difference matrix across the 14 flanking positions within ±7 residues of the target lysine. For **(A)**, **(B)** and **(D)**, performance was summarized across three random-seed runs. Values in parentheses indicate AUROC or AUPRC. **Alt text:** Performance of seven Kla site predictors under direct external testing, KlaAtlas retraining, and sequence similarity-based splitting, together with position-level attribution profiles and concordance between model-derived sequence preferences and the observed Kla motif.

All seven models were then retrained using the same KlaAtlas training and validation data under the protein-level split. Performance improved across all models, reaching AUROC values of 0.83–0.92 and AUPRC values of 0.70–0.87 (Figure 4B). HybridKla achieved the highest overall performance (AUROC = 0.92; AUPRC = 0.87). Relative to direct external testing, AUROC increased by 0.06–0.29 and AUPRC by 0.11–0.39, with the largest gains observed for PCBert-Kla (Figure 4C). The magnitude of these changes indicates that benchmark performance is strongly influenced by the training dataset and evaluation setting.

Local sequence redundancy was examined using the sequence similarity-based split. Under this setting, AUROC ranged from 0.78 to 0.88 and AUPRC from 0.67 to 0.81 (Figure 4D). Compared with the protein-level split, AUROC decreased by 0.01–0.05 for all seven models. AUPRC decreased by 0.02–0.06 for six models, while ABFF-Kla showed a small increase of 0.01 (Supplementary Fig. S4D). Reducing sequence similarity between training and test data therefore generally lowered measured performance.

Position-level interventional attribution was used to examine the sequence preferences learned by the KlaAtlas-retrained models. Attribution was concentrated around the target lysine, with the strongest contributions generally observed within ±7 residues (Figure 4E). Model-derived amino-acid preferences were positively correlated with the experimentally observed Kla motif, with Spearman correlations ranging from 0.65 to 0.79 (Figure 4F). HybridKla showed the highest concordance (ρ = 0.79), followed by PBertKla (ρ = 0.77).

The retrained models also differed substantially in the sites they prioritized. Among the union of top-10% candidate sites across the seven predictors, 5,503 sites were selected by all seven models, whereas 236,221 were selected by only one model (Supplementary Fig. S4E). For individual predictors, 90,750–145,827 top-ranked candidates were shared with at least one other model (Supplementary Fig. S4F). Similar benchmark performance therefore did not necessarily result in similar candidate-site rankings.

### Background definition and sequence context shape measured Kla predictor performance

Because background lysines represent sites without detected Kla rather than experimentally confirmed non-lactylated residues, we assessed how background construction affects predictor performance. Seven KlaAtlas-retrained models were evaluated using three background definitions: MS-observable lysines, protein-level background lysines and structurally buried MS-observable lysines with relative solvent accessibility (RSA) < 0.2 (Figure 5A). The same positive Kla sites and matched numbers of background lysines were used in each setting. With MS-observable lysines as background, AUROC ranged from 0.76 to 0.87 and AUPRC from 0.73 to 0.85. Performance was lower with the protein-level background (AUROC, 0.66–0.79; AUPRC, 0.64–0.77) but substantially higher when the background was restricted to buried lysines (AUROC, 0.87–0.96; AUPRC, 0.86–0.96). Removing peptide C-terminal lysines from the MS-observable background produced only modest changes (Supplementary Fig. S5A). These differences show that benchmark performance is sensitive to how background sites are defined.

**Figure 5.**
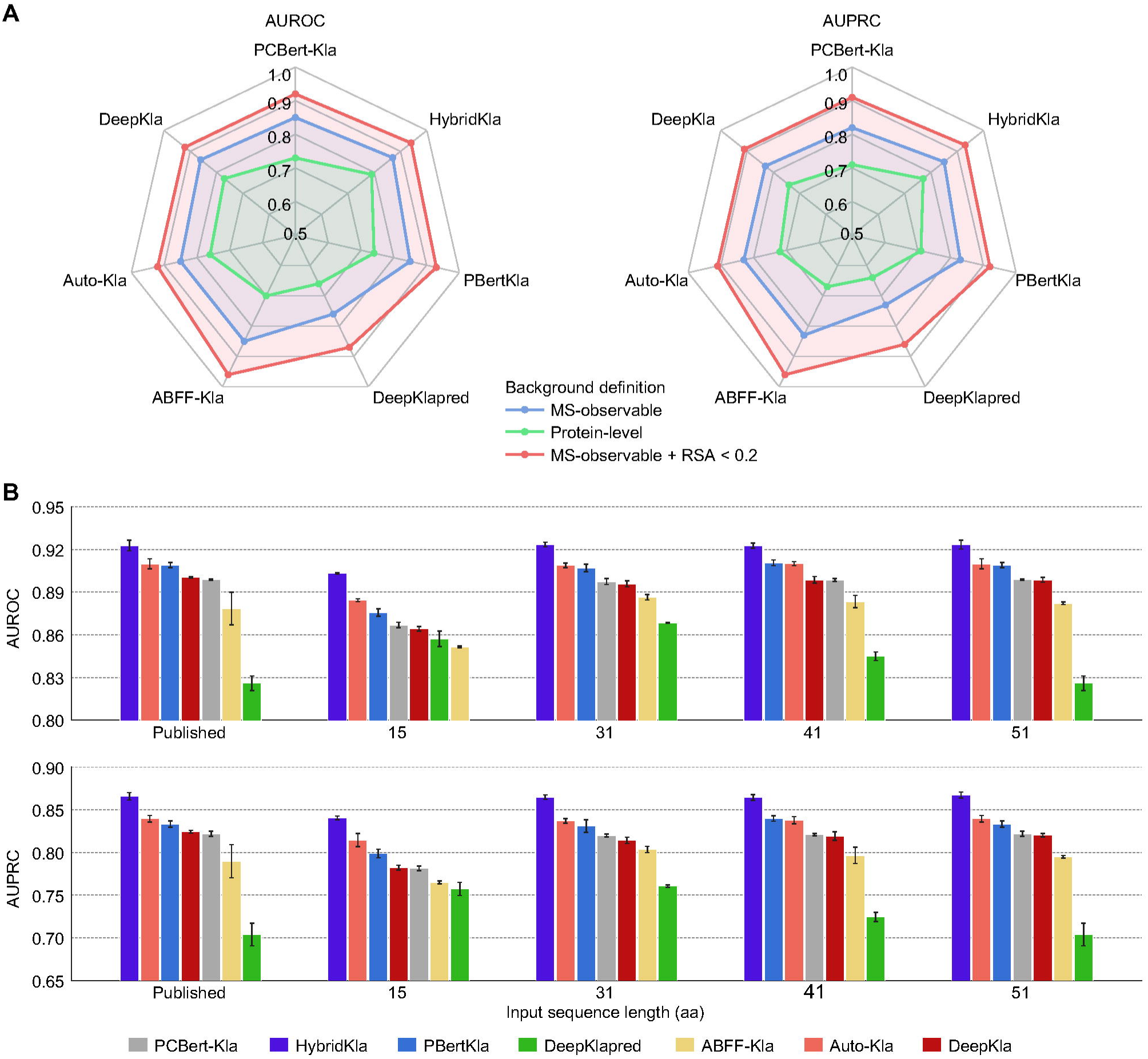
Effects of background definition and sequence context on Kla predictor performance. **(A)** Performance of seven KlaAtlas-retrained predictors under three background definitions: MS-observable lysines within experimentally detected peptides, protein-level background lysines from Kla-containing proteins, and structurally buried MS-observable lysines with RSA < 0.2. The same positive Kla set was used in all three settings, and matched numbers of background lysines were independently sampled 10 times for each background definition. Radar plots show mean AUROC and AUPRC across the 10 background subsamples, evaluated with one fixed model seed. **(B)** Effect of input sequence length on predictor performance. Each model was retrained and evaluated using its published input setting and standardized lysine-centered windows of 15, 31, 41, and 51 amino acids under the same protein-level data partitions. Published input lengths were 35 amino acids for ABFF-Kla, 45 amino acids for PBertKla, and 51 amino acids for the other five predictors. Upper and lower panels show AUROC and AUPRC, respectively. Bars and error bars indicate mean and standard deviation across three random-seed runs. **Alt text:** Comparison of Kla site predictor performance across three background definitions and different input sequence lengths. Performance differs across background definitions, while results are generally similar for sequence windows of 31–51 amino acids.

Sequence context was evaluated by retraining each model with standardized lysine-centered windows of 15, 31, 41 and 51 amino acids under the same protein-level partitions and comparing them with the published input setting (Figure 5B). The published predictors use input lengths ranging from 35 to 51 amino acids [12–18]. The 15-aa window generally produced lower AUROC and AUPRC, whereas performance was similar across the 31-, 41- and 51-aa windows for most models. Extending the local sequence context beyond 31 amino acids therefore provided little consistent improvement.

For the three protein language model-based predictors, local sequence windows were also compared with target-lysine embeddings derived from protein-scale sequence inputs. Protein-scale embeddings did not consistently outperform the 31–51-aa settings (Supplementary Fig. S5B). Extending sequence context to the protein scale did not provide a consistent advantage for Kla site prediction.

### Species context influences cross-species transfer and within-species performance

Cross-species transfer was evaluated by training the seven predictors using only human data and applying the finalized models to test sets from other species (Figure 6A; Supplementary Table S6). Human samples were partitioned into training, validation and internal test sets at the protein level, while all non-human samples were reserved for external testing.

**Figure 6.**
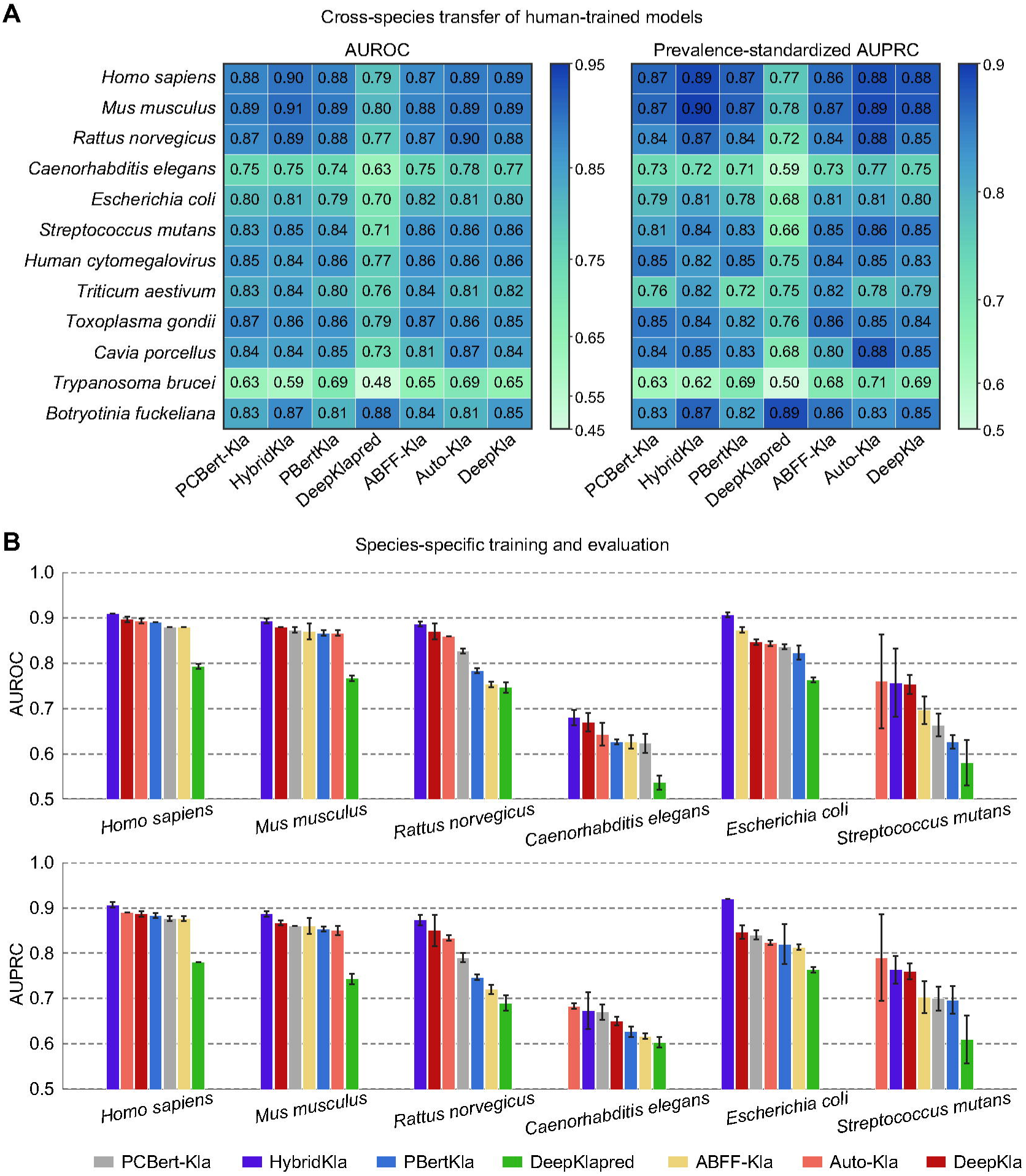
Cross-species transfer and species-specific performance of Kla site predictors. **(A)** Cross-species evaluation of human-trained models. Models were trained and selected using only the human training and validation subsets under the protein-level split. The resulting models were evaluated on the human internal test set and external test sets from 11 additional species without retraining. Heatmaps show mean AUROC and prevalence-standardized AUPRC across three random-seed runs for each model and species. Prevalence-standardized AUPRC was calculated using a common positive-class prevalence of 0.5. **(B)** Species-specific training and evaluation in *Homo sapiens*, *Mus musculus*, *Rattus norvegicus*, *Caenorhabditis elegans*, *Escherichia coli* and *Streptococcus mutans*. Samples from each species were independently partitioned using the protein-level split. Models were trained, selected and evaluated within the same species. Upper and lower panels show AUROC and AUPRC, respectively. Bars and error bars indicate mean and standard deviation across three random-seed runs. **Alt text:** Cross-species evaluation of human-trained Kla site predictors and species-specific training results. Performance is similar among human, mouse, and rat and more variable across several other species.

AUROC on the human test set ranged from 0.79 to 0.90. Similar performance was observed in mouse and rat, whereas larger differences emerged among the other species. AUROC ranged from 0.63 to 0.78 in *Caenorhabditis elegans* and from 0.48 to 0.69 in *Trypanosoma brucei*. Several other non-mammalian species retained substantially higher values (Figure 6A), indicating that transfer performance did not follow a simple pattern across species.

Because positive-class prevalence differed among species, AUPRC was additionally standardized to a common prevalence of 0.5 [24, 25]. The prevalence-standardized AUPRC showed a pattern broadly consistent with AUROC (Figure 6A), whereas conventional AUPRC varied more strongly across species (Supplementary Fig. S6A). Part of the apparent cross-species difference in precision-recall performance therefore reflected variation in class prevalence.

Species-specific training was also performed in six species with sufficient data. Each dataset was partitioned independently at the protein level, and models were trained and evaluated within the same species (Figure 6B). Performance remained relatively high in human, mouse and rat and was also strong in *Escherichia coli*. Greater model-to-model variation was observed in *C. elegans* and *Streptococcus mutans*. Concordance between model-derived sequence preferences and experimentally observed motifs also differed across species (Supplementary Fig. S6B). These analyses show that predictor performance depends on species context in both cross-species transfer and species-specific training, with no simple pattern across taxonomic groups.

### Independent DIA datasets provide external evaluation of KlaAtlas-trained predictors

The finalized KlaAtlas-trained predictors were evaluated on four independent DIA lactylome datasets that were excluded from KlaAtlas construction and all stages of model development (Supplementary Fig. S7; Supplementary Table S6). These included the in-house LAC293-Kla dataset and three published datasets, PGH-Kla [26], RAT-Kla [27] and RIH-Kla [28].

The models retained discriminative performance across the four datasets, although the magnitude differed among models and datasets. HybridKla showed consistently high AUROC and AUPRC, while several other predictors showed greater dataset-dependent variation (Supplementary Fig. S7; Supplementary Table S6). The results indicate that predictive patterns learned from KlaAtlas were retained when the models were applied to independent DIA lactylome data.

## Discussion

KlaAtlas was developed to address two related problems in lactylation-site prediction: heterogeneity in available experimental data and the lack of a common benchmark for comparing prediction models. By uniformly reprocessing public Kla-enriched MS/MS datasets, we generated a multi-species resource with traceable site-level evidence and used it to examine how benchmark design affects measured model performance. Our results show that predictor evaluation depends not only on model architecture, but also on how training and test data are constructed.

Models that performed well on their original test sets generally showed lower performance when applied directly to independently reprocessed KlaAtlas data, whereas retraining the same architectures on KlaAtlas improved all seven predictors. This indicates that differences in training data, preprocessing and benchmark composition can contribute substantially to reported performance differences among models. Performance also declined under sequence similarity-based splitting, consistent with concerns that protein overlap and local sequence redundancy can lead to optimistic estimates of generalization in residue-level PTM prediction [19–21]. In addition, models with similar AUROC and AUPRC values often prioritized different candidate sites, showing that similar benchmark performance does not necessarily imply similar biological predictions.

Background definition was another major source of variation. MS-observable lysines provide a more experimentally constrained background than all lysines on Kla-containing proteins, but they are not true biological negatives because undetected Kla may reflect context dependence, low abundance or incomplete sampling. Restricting the background to structurally buried lysines produced substantially higher apparent performance, illustrating how an easier background set can inflate benchmark metrics. Sequence context also mattered, although extending local windows beyond intermediate lengths or using protein-scale representations did not consistently improve prediction. These findings support treating both background construction and sequence context as explicit components of benchmark design.

Species context further influenced predictor behavior. Human-trained models transferred relatively well to mouse and rat but showed more variable performance in other species. The remaining differences after prevalence standardization suggest that class composition alone does not explain cross-species variation. Sequence composition, motif preference, sample size, experimental depth and background composition may all contribute. Evaluation on four independent DIA lactylome datasets provided an additional test outside the KlaAtlas development data and showed that predictive patterns learned from KlaAtlas were retained across distinct experimental settings.

KlaAtlas also provides information beyond model benchmarking. Cumulative discovery analysis indicated that the observed lactylome remains incompletely sampled, reinforcing that lack of detection should not be interpreted as absence of modification. Reidentified Kla sites showed characteristic sequence and structural features, including greater solvent accessibility and disorder-associated properties. PRM provided independent targeted-MS support for selected sites, including KlaAtlas-specific sites with limited prior recurrence. Cross-species mapping identified orthologous positions observed as Kla in multiple mammalian species, and overlaps with other lysine acylations exceeded within-protein random expectation. These observations may help prioritize sites for future study, but they do not by themselves establish functional conservation, simultaneous modification or regulatory crosstalk.

Several limitations remain. Although all datasets were processed using the same computational workflow, the underlying experiments differ in biological material, enrichment strategy, sample preparation, instrument platform and acquisition depth [8–10]. Site assignments remain subject to identification and localization uncertainty, and routine MS/MS does not distinguish D- from L-lactyllysine [22]. Background sets may contain undetected Kla sites, while cross-species and tissue-level comparisons are limited by uneven MS coverage. PRM and independent DIA analyses provide additional analytical support but do not establish site-specific biological function. Reproduction of published predictors may also be affected by differences in released code and incompletely documented implementation details.

KlaAtlas therefore provides both an MS-supported lactylome resource and a benchmark for evaluating how data construction influences Kla-site prediction. The framework may also be useful for other post-translational modification prediction problems in which experimentally observed positives are incomplete and true negatives are difficult to define.

## Materials and methods

### Public Kla-enriched MS/MS dataset retrieval and selection

Public Kla-enriched MS/MS datasets were retrieved from proteomics repositories. ProteomeXchange [29] served as the primary search entry point, covering repositories including PRIDE, iProX, MassIVE and jPOST. The “Browse ProteomeXchange datasets” interface was searched using the keyword “lactylation”, with inclusion restricted to datasets announced before August 2025. This search returned 88 records. Each record was manually reviewed to confirm the use of lactylation enrichment and the public availability of corresponding raw MS/MS files, resulting in 67 candidate datasets.

Datasets were then excluded if they lacked a corresponding publication, had insufficiently documented experimental context or lactylation-enrichment procedures, used raw file formats that could not be processed by MaxQuant, or involved species with fewer than 100 reviewed UniProt protein entries. This filtering step left 43 ProteomeXchange datasets.

NODE (The National Omics Data Encyclopedia) [30] was searched using the same eligibility criteria and contributed one additional dataset. A total of 44 public Kla-enriched MS/MS datasets were therefore included for standardized reanalysis. Repository accession, publication source, species, sample category, biological condition, Kla enrichment method, MS platform, quantification strategy, raw-file number and identification depth are summarized in Supplementary Table S1.

### Standardized reanalysis of public Kla-enriched MS/MS datasets

All 438 raw MS/MS files from the 44 eligible Kla-enriched datasets were reprocessed using a common workflow. Database searching was performed with MaxQuant version 2.6.3 [31–33]. Each dataset was processed as an independent search task. Reviewed UniProt protein sequences were used as the species-specific reference database [34], together with the MaxQuant database of common laboratory contaminants.

The same core search settings were used across datasets. Enzyme specificity was set to Trypsin/P, allowing up to two missed cleavages. Carbamidomethylation of cysteine was set as a fixed modification. Methionine oxidation, protein N-terminal acetylation and lysine lactylation (+72.0211 Da) were set as variable modifications. The minimum peptide length was seven amino acids. Instrument-dependent parameters were kept at the MaxQuant defaults for the corresponding raw-file type. False discovery rates were controlled at 1% at the PSM, peptide and protein levels using the target-decoy strategy. Additional filtering required an Andromeda score ≥40 and a delta score ≥6.

The MaxQuant output files “*Lactylation (K)Sites.txt*”, “*msms.txt*” and “*peptides.txt*” were used for downstream processing. Reverse and potential-contaminant entries were removed according to the MaxQuant annotations. A Kla site was retained in the principal KlaAtlas resource if at least one supporting assignment had a localization probability ≥0.75. Sites supported only by assignments below 0.75 were retained separately as ambiguously localized events.

Complete MaxQuant search parameter XML files are available through the KlaAtlas website. Because routine MS/MS measurements of the +72.0211-Da mass shift do not distinguish D- from L-lactyllysine [22], all retained sites were treated as stereochemically unresolved Kla assignments.

### Kla site processing and KlaAtlas construction

Kla records were extracted from the MaxQuant “*Lactylation (K)Sites.txt*” output. The “*Proteins*” and “*Positions within proteins*” fields were split at semicolons, and each protein-position pair was converted into a separate site record. MS/MS-level information, including raw-file name, scan number and identification-quality metrics, was retrieved from “*msms.txt*” using the corresponding MS/MS identifiers.

Each site was defined by its protein accession and one-based residue position. Records from different datasets were merged according to this identifier. The resulting site-level data, source-dataset information and supporting MS evidence were compiled into “*k_site_positive.tsv*” for downstream analysis.

For each unique Kla site, we recorded the number of supporting MS/MS scans and the number of distinct raw files in which the site was identified. For comparison with the published HybridKla dataset, sites were matched by UniProt accession and one-based residue position.

### Cumulative Kla site discovery analysis

Cumulative Kla site discovery was assessed at the raw-file level. Each raw file was treated as one sampling unit, and Kla sites were defined by protein accession and one-based residue position. The order of the raw files was randomly permuted, and unique Kla sites were accumulated sequentially. The cumulative number of sites was recorded after each additional raw file. This procedure was repeated 100 times. The mean and standard deviation of the cumulative site count were calculated at each sampling step.

### Definition of positive and background lysine sites

MS-supported Kla sites with at least one assignment reaching a localization probability ≥0.75 were defined as positive sites. For the principal predictor benchmark, lysine-containing peptides were extracted from “*peptides.txt*” after removal of reverse and contaminant entries. Lysine residues within these identified peptides were considered MS-observable.

The benchmark background was constructed from MS-observable lysines without Kla evidence. Retained Kla sites and ambiguously localized Kla sites with localization probability <0.75 were excluded. Lysines annotated as positive Kla sites in the training datasets of the seven published predictors were also removed.

MS-observable background lysines were treated as sites without detected Kla under the available experimental conditions, rather than as confirmed non-lactylated residues. For descriptive sequence and structural analyses, a separate protein-matched background was used. This background consisted of lysines from proteins containing observed Kla sites and was defined independently for the corresponding analyses.

### Sequence-context analysis

Lysine-centered sequence windows containing seven residues on each side of the target lysine were extracted from the corresponding protein sequences. For the human analysis, Kla sites were compared with protein-matched background lysines. The frequency of each of the 20 standard amino acids was calculated at every flanking position. Sequence preferences were expressed as the frequency difference between Kla and background sites. The same analysis was performed separately for each species.

For cross-species comparison, species-specific enrichment profiles were calculated from the same ±7-residue windows. A pseudocount of 1 × 10^-3^ was added to the Kla and background frequency matrices. Log2-odds enrichment was then calculated for each amino acid at each flanking position:

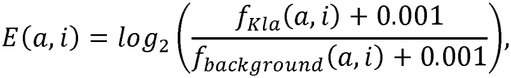

where *f_kla_*(*a,i*) and *f_background_*(*a,i*) are the frequencies of amino acid *a* at relative position *i* among Kla and background sites, respectively. The target lysine was excluded, resulting in a 20 × 14 enrichment matrix for each species. Each matrix was converted to a 280-dimensional vector. Pairwise similarity between species was calculated using cosine similarity.

### Structural and disorder-related feature analysis

Structural accessibility and disorder-related features were calculated for Kla sites and protein-matched background lysines. AlphaFold-predicted structures were obtained from the AlphaFold Protein Structure Database through the EMBL-EBI AlphaFold API using UniProt accessions [35, 36]. Proteins without an available AlphaFold structure were excluded from structure-based analyses.

Residue-level accessible surface area was calculated using DSSP version 4.5.3 [37]. Relative solvent accessibility (RSA) was obtained by normalizing the accessible surface area of each residue to the theoretical maximum for the corresponding amino acid type. The RSA of the target lysine was used as the site-level accessibility measure. Neighborhood accessibility was also calculated for residues within 10 Å of the target lysine and for residues within ±7 sequence positions.

Residue-level disorder scores were calculated using IUPred2A version 2.1.7 [38] with the default disorder prediction mode. The score of the target lysine was used as the site-level disorder measure. Mean disorder scores were also calculated across the ±7-residue sequence window. Intrinsically disordered regions were defined as continuous segments of at least five residues with disorder scores >0.5. For each lysine, the sequence distance to the nearest intrinsically disordered region was calculated.

Structural and disorder-related features were compared between Kla sites and background lysines using the Mann–Whitney U test. P values from multiple comparisons were adjusted using the Benjamini–Hochberg procedure.

### Gene Ontology enrichment analysis

Gene Ontology biological process enrichment analysis was performed using human proteins carrying reidentified Kla sites. The protein list was submitted to the DAVID Bioinformatics Resources web server [39], and the GOTERM_BP_DIRECT category was used for enrichment analysis. Terms were retained if they met all three criteria: Benjamini-adjusted *P* < 0.05, fold enrichment >2 and count ≥20. Here, count refers to the number of input proteins assigned to a given GO term. Retained terms were ranked by fold enrichment in descending order.

### Cross-species orthology mapping and MS observability

One-to-one orthologous relationships among human, mouse and rat were obtained from Ensembl BioMart [40]. Reviewed UniProt proteins with unambiguous gene annotations were used as reference sequences. Human–mouse and human–rat protein pairs were globally aligned using a BLOSUM62-based alignment [41]. A lysine position was considered confidently mapped when lysine was aligned to lysine in both species, global sequence identity was ≥0.45 and local identity within ±10 residues of the target lysine was ≥0.60.

For each mapped lysine position, Kla evidence and peptide-level MS observability were evaluated separately in each species. A site was classified as “Kla observed” if at least one supporting assignment had a localization probability ≥0.75. It was classified as “MS-observable, Kla not detected” if the mapped lysine was covered by an identified peptide but lacked Kla evidence meeting the ≥0.75 localization threshold. Sites without confident mapping or peptide-level coverage were classified as “not evaluable”.

Sites with Kla observed in at least two species were classified as “cross-species observed”. Sites observed in only one species were classified as “currently species-restricted” when the corresponding lysine positions in all other evaluable species were MS-observable without Kla evidence meeting the ≥0.75 localization threshold. Sites observed in fewer than two species and with at least one comparison species classified as not evaluable were assigned to “insufficient cross-species evidence”.

### Same-site overlap with other lysine acylations and within-protein permutation

Human lysine acetylation (Kac), succinylation (Ksucc), crotonylation (Kcr) and malonylation (Kmal) annotations were obtained from CPLM 4.0 [42] and dbPTM 2025 [43]. Records from the two resources were combined and validated against the corresponding protein sequence. Duplicate records were removed using UniProt accession, one-based residue position and modification type. Same-site overlap with Kla required an exact match of protein accession and residue position. Kla sites without any of the four comparator acylations were classified as currently Kla-only.

A within-protein permutation test was used to evaluate whether the observed same-site overlaps exceeded random expectation. Kla sites remained fixed. For each comparator acylation, the same number of modified lysines observed in a given protein was randomly assigned to lysine residues within that protein. This procedure preserved the number of comparator sites per protein. A total of 10,000 permutations were performed.

Fold enrichment was calculated as the observed overlap divided by the mean overlap across permutations. Empirical *P* values were calculated as the proportion of permutations with an overlap equal to or greater than the observed value, using a +1 correction.

### Selection of candidate Kla sites for PRM

Candidate sites for PRM analysis were selected from two HEK293T Kla datasets in KlaAtlas (PXD028488 and PXD033454), which together contained 412 unique Kla sites. Candidates were prioritized according to MS evidence and peptide suitability. Priority was given to sites supported by at least two MS/MS scans and two raw files across KlaAtlas, as well as at least two high-quality MS/MS scans and two raw files in the HEK293T datasets. Representative peptides were required to be 7–25 amino acids long. The target lysine could not occur at the peptide C terminus, and no more than two additional internal lysine or arginine residues were allowed. Sites with high-confidence localization evidence in both HEK293T datasets were given additional priority. Peptide-to-protein mapping and site assignment were manually checked to exclude ambiguous cases.

Eligible candidates were ranked using a composite PRM-priority score. The score combined five components: recurrence and reproducibility across the HEK293T datasets, peptide suitability and mapping risk, localization and identification confidence, supporting evidence from additional datasets, and structural accessibility. The corresponding weights were 0.35, 0.25, 0.20, 0.10 and 0.10, respectively. The composite score was calculated as the weighted sum of the five component scores. Ranked candidates were further reviewed for peptide mapping, localization evidence and the presence of site-informative fragment ions in the supporting MS/MS spectra.

Candidates were classified as reference or KlaAtlas-specific according to their presence in the pooled positive sequence sets used by the seven published Kla predictors evaluated in this study. After ranking and manual review, 20 reference and 10 KlaAtlas-specific sites were selected as primary candidates. Five additional backup sites were selected from each group. The final PRM panel therefore contained 40 sites, including 25 reference and 15 KlaAtlas-specific candidates. The complete candidate list, supporting evidence and PRM outcomes are provided in Supplementary Table S5.

### HEK293T sample preparation, Kla enrichment and PRM acquisition

HEK293T cells were obtained from the American Type Culture Collection (ATCC; CRL-3216). Approximately 5 × 10^7^ cells were treated with 50 mM sodium lactate (Sigma-Aldrich; Cat. No. 71718) for 24 h. Cells were collected by centrifugation at 1,000 rpm for 5 min, washed once with phosphate-buffered saline (PBS), and centrifuged again under the same conditions. The cell pellet was snap-frozen in liquid nitrogen and stored until protein extraction.

Cell pellets were lysed in SDT buffer, heated for 3 min and sonicated for 2 min. Lysates were centrifuged at 16,000 × g for 20 min at 4 °C. The supernatant was collected, and protein concentration was measured using the BCA assay.

Proteins were digested using the filter-aided sample preparation (FASP) procedure [44]. Proteins were reduced with 100 mM dithiothreitol (DTT) by heating for 5 min and transferred to 10-kDa molecular-weight-cutoff filters containing UA buffer (8 M urea and 150 mM Tris-HCl, pH 8.0). Cysteine residues were alkylated with 50 mM iodoacetamide for 30 min at room temperature in the dark. The filters were washed with UA buffer followed by ammonium bicarbonate buffer. Proteins were then digested with 6 μg trypsin at 37 °C for 16–18 h. Peptides were collected, acidified with 0.1% trifluoroacetic acid, desalted using C18 cartridges and vacuum-dried.

Lysine-lactylated peptides were enriched using a Lactylation Peptide Enrichment Kit (Bioprofile; Cat. No. SHBP0618-A). The enriched peptides were desalted using C18 cartridges and vacuum-dried before LC-PRM/MS analysis.

For LC-PRM/MS analysis, 2 μg of enriched peptides were loaded onto an Easy-nLC 1200 system (Thermo Scientific) equipped with a C18 analytical column (75 μm × 150 mm, 3 μm; Dr. Maisch GmbH). Mobile phase A was 0.1% formic acid in water, and mobile phase B was 0.1% formic acid in 95% acetonitrile. Peptides were separated at 300 nL/min using a 60-min gradient: 2–5% B from 0 to 5 min, 5–23% B from 5 to 45 min, 23–40% B from 45 to 50 min, 40–100% B from 50 to 52 min, and 100% B from 52 to 60 min.

PRM analysis was performed on a Q Exactive HF-X mass spectrometer (Thermo Scientific) in positive-ion mode. Full MS scans were acquired over an m/z range of 300–1,200 at a resolution of 60,000 at m/z 200. The automatic gain control (AGC) target was 3 × 10^6^, and the maximum injection time was 50 ms. Target precursor ions were selected using an inclusion list and fragmented by higher-energy collisional dissociation (HCD). MS2 spectra were acquired at a resolution of 30,000 at m/z 200, with an AGC target of 1 × 10^6^, a maximum injection time of 100 ms, an isolation window of 1.6 Th and a normalized collision energy of 28.

### PRM data processing and support criteria

PRM raw files were processed using Skyline [45]. Precursor and product-ion chromatograms were extracted for each targeted peptide. Product ions with strong signal intensity and well-defined chromatographic profiles were selected. Three to five fragment-ion transitions were used when available. Peak areas were extracted for the selected transitions, and their summed area was used as the peptide-level PRM signal.

PRM evidence was manually evaluated at both the MS/MS-spectrum and chromatographic levels. A Kla site was classified as PRM-supported when the targeted modified peptide was detected, fragment-ion evidence supported localization of lactylation to the target lysine, and the monitored product-ion transitions co-eluted at the expected retention time. For peptides containing multiple potentially modifiable lysines, site-informative fragment ions were examined specifically to support site localization.

Candidates without sufficient site-localizing fragment-ion or chromatographic evidence were classified as not supported under the current PRM conditions. These candidates were not considered negative Kla sites.

### Biological-context analysis of PRM-supported Kla sites

The 21 PRM-supported Kla sites were examined across 23 comparisons from 16 human datasets. Quantitative values were obtained from KlaAtlas by summing valid MaxQuant evidence intensities for each site within each raw file and quantification channel. Only positive intensities with localization probability ≥0.75, unambiguous modified-peptide assignment and sufficient quantitative coverage were retained. Sample and channel assignments followed the experimental designs summarized in Supplementary Table S1.

Intensities were log2-transformed and, where needed, median-centered within each study. For TMT datasets, fractions from the same sample were summed before log2 transformation. Condition-versus-reference effects were calculated as differences between group mean log2 intensities, or as mean within-patient differences for paired tissue comparisons. SILAC ratios were oriented as condition/reference, and available fraction-level or label-swap log2 ratios were summarized by the median. Median centering used eligible quantified Kla sites within each study by subtracting the corresponding sample- or channel-level median log2 intensity, or the median oriented log2 ratio for SILAC datasets.

The resulting site-by-comparison log2 fold-change matrix was visualized using Python/Matplotlib. Columns were grouped by biological condition, and rows were organized into manually curated protein-function categories based on UniProt annotations.

### Benchmark dataset construction

The positive and background lysine sites defined above were used to construct the benchmark datasets. A lysine-centered sequence window was extracted from the corresponding protein sequence for each site. In the principal benchmark, the input length for each predictor followed the original publication or released implementation. Sites near protein termini were padded to maintain a fixed input length, with padding symbols converted as required by each model.

For the sequence-length comparison, lysine-centered windows of 15, 31, 41 and 51 amino acids were generated, corresponding to ±7, ±15, ±20 and ±25 residues around the target lysine. The same protein-level training, validation and test assignments were used for all window-length settings.

### Dataset splitting strategies

Benchmark datasets were divided into training, validation and test subsets at an 8:1:1 ratio using two splitting strategies.

For the protein-level split, all lysine-centered samples from the same protein were assigned to a single subset. This prevented proteins from being shared across the training, validation and test sets. The protein-level split was used as the default partitioning scheme.

For the sequence similarity-based split, 51-aa lysine-centered windows were clustered using CD-HIT with a sequence-identity threshold of 50% [46, 47]. Data were partitioned at the cluster level, with all samples from the same cluster assigned to a single subset. This split was used to reduce local sequence redundancy between the training, validation and test sets.

Sample counts and class proportions for all partitions are summarized in Supplementary Table S6.

### Published model datasets and input lengths

Datasets used by the published Kla site predictors were obtained from the supplementary materials or public repositories associated with the original studies. Dataset composition and sample counts are summarized in Supplementary Table S6. Model-specific input lengths were taken from the corresponding publications or released implementations.

The input lengths were 35 amino acids for ABFF-Kla, 45 amino acids for PBertKla, and 51 amino acids for DeepKla, Auto-Kla, DeepKlapred, HybridKla and PCBert-Kla. These correspond to ±17, ±22 and ±25 residues around the target lysine, respectively. The original model-specific input lengths were retained for model reproduction and direct external evaluation.

FSL-Kla [11] was excluded from the main benchmark because its few-shot learning design and input/output formulation were not directly comparable with the seven predictors evaluated under the common benchmark setting.

### Model implementation and standardized training

Seven published Kla site predictors were evaluated: DeepKla [12], Auto-Kla [13], ABFF-Kla [14], DeepKlapred [15], HybridKla [16], PBertKla [17] and PCBert-Kla [18]. Publicly available source code was used when feasible. Otherwise, models were reimplemented according to the original publications and released implementations. Model-specific architectures and input representations were preserved as closely as possible.

A common training and model-selection procedure was applied across predictors. Unless otherwise specified, models were trained with a batch size of 512 for up to 100 epochs. Early stopping was based on validation AUROC with a patience of five epochs. Optimizers, loss functions, learning rates and other model-specific settings are listed in Supplementary Table S7.

Learning rates were optimized separately for each predictor using only the original non-test data. When no independent validation set was available, 10% of the non-test samples were randomly assigned to validation and the remaining 90% to training. Optuna [48] was used to search learning rates from 1 × 10^-5^ to 1 × 10^-2^ with 30 trials per model. The learning rate with the highest validation AUROC was selected and then fixed for model reproduction and KlaAtlas retraining. Original test samples were not used for training, early stopping, model selection or hyperparameter optimization.

For model reproduction, each predictor was trained using its original non-test data and evaluated on the corresponding original test set. Only format conversion and, when necessary, separation of the original non-test data into training and validation subsets were performed. The reproduced models were then applied directly to the held-out KlaAtlas test set for external evaluation.

For KlaAtlas retraining, models were trained using the KlaAtlas training and validation subsets and evaluated on the corresponding held-out test subset. The same procedure was used for both the protein-level and sequence similarity-based partitions. Test samples were excluded from all training and model-selection steps. Benchmark composition is summarized in Supplementary Table S6. The train, validation and test assignments used in the benchmark analyses are available in the associated GitHub repository.

An additional evaluation was performed on KlaAtlas sites not represented in the published predictor training datasets. Positive sites in the held-out KlaAtlas test set that overlapped with published training positives were removed. The remaining positive sites were combined with an equal number of background lysines from the same held-out partition. The original-data-trained models were applied directly to this class-balanced set without retraining or additional model selection.

### Sensitivity to background definition

To assess the effect of background construction on predictor evaluation, three background definitions were compared using the same positive Kla sites and matched numbers of background lysines: (i) MS-observable lysines within experimentally detected peptides without retained or ambiguous Kla evidence; (ii) other lysines on Kla-containing proteins irrespective of peptide-level MS observability; and (iii) MS-observable lysines with relative solvent accessibility (RSA) <0.2. Protein-level training, validation and test partitions were generated using the same splitting procedure, and models were retrained and evaluated under the common training framework described above.

As an additional sensitivity analysis, peptide C-terminal lysines were removed from the MS-observable background pool, followed by the same sampling, partitioning and model-training procedures.

### Sequence-window and protein-scale PLM analyses

To evaluate the effect of local sequence context, each predictor was retrained using lysine-centered windows of 15, 31, 41 and 51 amino acids under the same protein-level training, validation and test partitions. Model architecture, training procedure and evaluation settings were otherwise kept unchanged across window lengths.

For the three protein language model-based predictors, PCBert-Kla, HybridKla and PBertKla, a protein-scale representation was also evaluated. Protein sequences of up to 1,022 amino acids were provided to the pretrained encoder as full sequences. For longer proteins, a contiguous 1,022-residue segment centered on the target lysine was used. The segment was shifted as needed to remain within the protein boundaries. The 1,022-residue limit accommodated the 1,024-token input length of the pretrained encoders, including special tokens. The hidden representation of the target lysine was used as the site-level embedding. The remaining model architecture, training procedure and protein-level data partitions were unchanged.

### Cross-species transfer and species-specific training

For cross-species transfer analysis, the human benchmark dataset was divided into training, validation and internal test subsets using the protein-level split. Models were trained on the human training subset, with early stopping and model selection based on the human validation subset. The human-trained models were then applied without retraining to datasets from other species, which were used exclusively as external test sets.

For species-specific training, species with sufficient data for model training and evaluation were analyzed independently. For each species, equal numbers of positive and background lysine sites were initially sampled before protein-level partitioning. The resulting dataset was then divided into training, validation and test subsets using the protein-level split. Models were trained and selected using the training and validation subsets from the same species and evaluated on the corresponding held-out test subset. The same model architectures and training procedure described above were used across species.

### Performance evaluation

Model performance was evaluated using the predicted probability of the Kla class. MS-supported Kla sites were labeled as 1 and background lysines as 0. AUROC and AUPRC were calculated without applying a fixed classification threshold.

For the main benchmark analyses, each model was trained and evaluated independently using three random seeds. AUROC and AUPRC were reported as the mean and standard deviation across the three runs.

For the class-balanced evaluation of Kla sites not represented in the published training datasets, 10 independently sampled evaluation sets were generated. Each set was evaluated using three model seeds, resulting in 30 evaluations per model. For the background-definition analyses and independent DIA evaluations, positive sites were kept fixed and 10 independent background samples were generated. Each background sample was evaluated using one fixed model seed. Performance was summarized as the mean and standard deviation across the corresponding evaluations. Sample counts, class proportions and detailed performance metrics are summarized in Supplementary Table S6.

### Prevalence-standardized AUPRC

Because AUPRC depends on class prevalence [24, 25], cross-species AUPRC values were additionally standardized to a common positive-class prevalence of 0.5. At each prediction threshold, recall equals the true-positive rate (TPR), and precision was recalculated from the TPR and false-positive rate (FPR) as:

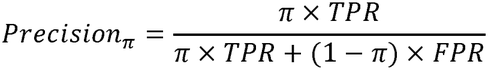

where π is the standardized positive-class prevalence, set to 0.5. Prevalence-standardized AUPRC was calculated from the resulting precision–recall curve. Conventional AUPRC based on the observed class prevalence was calculated separately.

### Position attribution and experimental motif concordance

Position-level interventional attribution was performed for the seven KlaAtlas-retrained models using a fixed held-out test set. Sequences were represented in a common 51-aa lysine-centered coordinate system. Models with shorter input windows retained their original receptive fields.

For each sequence, the residue at a given position was replaced with amino acids sampled from the position-specific distribution of the training-background sequences, while all other positions remained unchanged. Sixteen substitutions were sampled at each position. Model-specific input features were recomputed after each substitution. The signed contribution of a position was calculated as the predicted Kla probability of the original sequence minus the mean predicted probability after the 16 substitutions at that position. A positive value therefore indicated that replacing the original residue reduced the predicted Kla probability, whereas a negative value indicated an increase after substitution. Overall positional importance was calculated as the mean absolute contribution across the evaluated test sequences.

To compare model-derived amino-acid preferences with experimentally observed sequence preferences, a signed attribution matrix was constructed for each model. At each relative position, attribution values were averaged over test sequences containing each amino acid at that position. The experimental motif matrix was calculated from the difference in amino-acid frequency between Kla and background sites. Both matrices were restricted to the 14 flanking positions within ±7 residues of the target lysine, resulting in a 20 × 14 matrix. Each matrix was flattened into a 280-dimensional vector, and concordance between model-derived attribution and the experimental motif was quantified using Spearman correlation.

### Top-ranked candidate-site overlap analysis

All lysine residues in the reviewed UniProt protein sequences used in this study were scored by each KlaAtlas-retrained predictor. Sites were identified by UniProt accession and one-based residue position. Reidentified Kla sites were removed before ranking. For each model, the remaining lysine sites from all species were ranked by predicted Kla probability, and the top 10% were retained as candidate sites.

Overlap was assessed across the seven model-specific candidate sets. For a given predictor, a candidate was classified as shared if the same site appeared in the top 10% of at least one other model.

### In-house DIA lactylome generation

The LAC293-Kla sample was processed using the same SDT-based protein extraction, FASP digestion and lactylated-peptide enrichment procedures used for the PRM experiments, with an additional homogenization step during sample preparation. Enriched peptides were analyzed using a Vanquish Neo UHPLC system coupled to an Orbitrap Astral Zoom mass spectrometer (Thermo Fisher Scientific), following trapping on a PepMap Neo C18 column and separation on a μPAC Neo High Throughput column with an acetonitrile gradient up to 45%. DIA data were acquired in positive-ion mode over an MS1 range of *m/z* 380–980 at a resolution of 240,000. MS2 spectra were acquired at a resolution of 80,000 using HCD fragmentation, a 2-Th isolation window and a normalized collision energy of 25%.

Raw DIA data were processed using Spectronaut version 20 (Biognosys AG) [49] with the directDIA workflow against the UniProtKB human reference proteome downloaded on March 31, 2026 (83,526 entries). Trypsin digestion allowed up to four missed cleavages. Carbamidomethylation of cysteine was specified as a fixed modification, whereas methionine oxidation, protein N-terminal acetylation and lysine lactylation were variable modifications. Precursor and fragment-ion mass tolerances were 10 and 20 ppm, respectively. A target-reverse strategy was used, with PSM- and protein-level FDR thresholds both set to 1%.

### Independent DIA datasets and evaluation

Four independent DIA lactylome datasets were used for external evaluation and were excluded from KlaAtlas construction and all stages of model development, including training, validation, early stopping, hyperparameter optimization and model selection. These included the in-house LAC293-Kla dataset generated from HEK293T cells and three published datasets: PGH-Kla (PXD073311), generated by Astral DIA in human umbilical vein endothelial cells following *Porphyromonas gingivalis* infection [26]; RIH-Kla (PXD066351), generated by timsTOF Pro 2 dia-PASEF in HCT116 cells following co-culture with *Roseburia intestinalis* [28]; and RAT-Kla, generated by timsTOF Pro dia-PASEF in rat hippocampal samples from a vascular dementia and electroacupuncture study [27].

For each DIA dataset, Kla sites overlapping with positive KlaAtlas sites were excluded, and the remaining DIA Kla sites were used as the positive evaluation set. Background lysines were sampled from the KlaAtlas MS-observable background pool after excluding Kla sites identified in the corresponding DIA dataset. For each evaluation, an equal number of background lysines were randomly sampled to obtain a 1:1 positive-to-background ratio. The positive set was kept fixed, whereas background sampling was independently repeated 10 times. Finalized KlaAtlas-trained models were applied directly without further training or model selection using one fixed model seed. AUROC and AUPRC were calculated for each background subsample and summarized as the mean and standard deviation across the 10 evaluations. Dataset composition and final evaluation sample counts are provided in Supplementary Table S6.

### Statistical analysis and visualization

Statistical analyses were performed primarily in Python unless otherwise specified. AUROC and AUPRC were calculated using scikit-learn [50], and Mann–Whitney U tests were performed using SciPy [51]. Where applicable, multiple-testing correction was performed using the Benjamini–Hochberg procedure [52]. Data processing and table manipulation were conducted using NumPy 1.26.4 and pandas 2.3.3. Figures were generated using matplotlib 3.7.0, seaborn 0.13.2, pycirclize 1.10.1, logomaker 0.8.7 and matplotlib-venn 1.1.2 in Python, and ggplot2 4.0.3 and ggVennDiagram 1.5.7 in R.

### Data availability

Metadata and accession numbers for the 44 public Kla-enriched MS/MS datasets are provided in Supplementary Table S1, with raw data available from the corresponding public repositories. The reprocessed KlaAtlas resource and benchmark datasets are available at https://compbiozhanglab.com/klaatlas/ and https://github.com/ZhangMenghuan-Tongji/KlaBenchmark, respectively. The PRM and in-house DIA mass spectrometry data generated in this study have been deposited in ProteomeXchange via iProX under accession PXD086788.

### Code availability

Source code for model reproduction, KlaAtlas-based retraining, prediction and performance evaluation is available at https://github.com/ZhangMenghuan-Tongji/KlaBenchmark.

### CRediT Authorship Contribution Statement

Menghuan Zhang: Conceptualization, Methodology, Supervision, Project administration, Resources, Writing – original draft, Writing – review & editing. Yiqi Li: Data curation, Formal analysis, Investigation, Software, Validation, Visualization, Resources, Writing – review & editing. Yueyao Wu: Investigation, Validation. Yizhi Zhang: Data curation, Investigation. Tao Yang: Data curation, Formal analysis, Visualization. Kailin Tang: Formal analysis, Visualization. Jing Zhang: Methodology, Supervision, Writing – review & editing. All authors have read and approved the final manuscript.

### Supplementary material

Supplementary figures and tables associated with this article are available.

## Acknowledgments

None.

