## Supplementary Figure for "A standardized multi-species lysine lactylome for leakage-aware benchmarking of lactylation site predictors"

[*]Correspondence: Menghuan Zhang, 1239 Siping Road, Shanghai 200092, China; E-mail: zhangmenghuan@tongji.edu.cn; Jing Zhang, 1239 Siping Road, Shanghai 200092, China; E-mail: zhangjingwt@tongji.edu.cn.

### Supplementary Figures

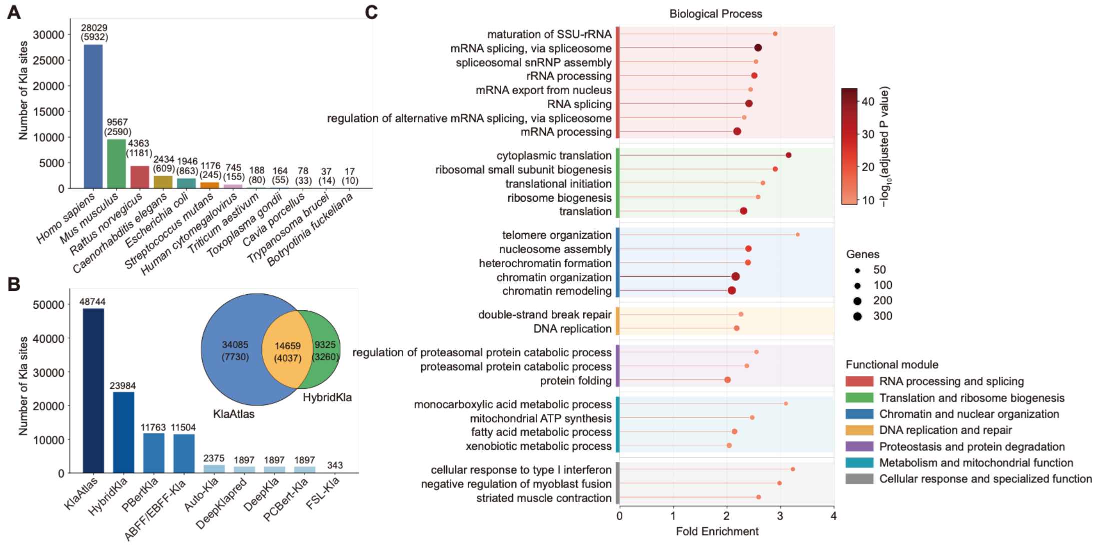



**Supplementary Fig. S1. Species distribution, comparison with published Kla predictor datasets, and functional enrichment of KlaAtlas. (Related to Figure 2).**

**(A)** Numbers of reidentified Kla sites across the 12 species represented in KlaAtlas. Numbers above the bars indicate Kla sites, and numbers in parentheses indicate Kla-containing proteins.

**(B)** Comparison of Kla-site numbers in KlaAtlas and the datasets used by published Kla site predictors. The inset Venn diagram shows site-level overlap between KlaAtlas and HybridKla. Values outside parentheses indicate numbers of Kla sites, and values in parentheses indicate numbers of corresponding proteins.

**(C)** Gene Ontology biological process enrichment of human KlaAtlas proteins. Representative terms are grouped into functional modules. The x-axis shows fold enrichment, point size indicates the number of KlaAtlas proteins associated with each term, and color represents −log10 of the Benjamini-adjusted *P* value.

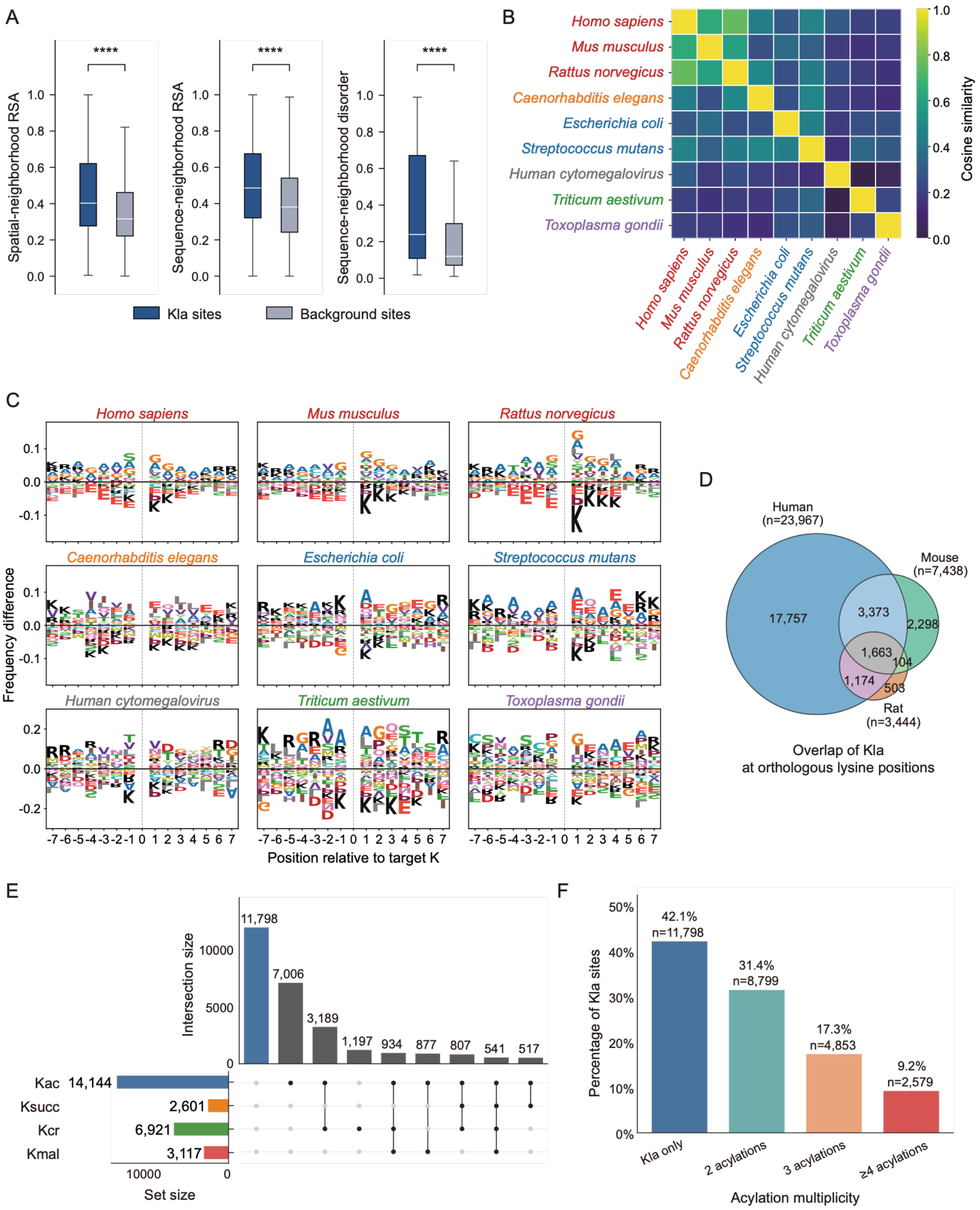


**Supplementary Fig. S2. Additional structural, sequence, cross-species, and lysine-acylation characteristics of KlaAtlas sites. (Related to Figure 2).**

**(A)** Neighborhood-level structural and disorder features of human Kla sites and protein-matched background lysines. Spatial-neighborhood RSA was calculated for residues within 10 Å of the target lysine, whereas sequence-neighborhood RSA and disorder were calculated across the ±7-residue sequence window. Comparisons were performed using the Mann–Whitney U test followed by Benjamini–Hochberg correction. ****, adjusted $P < 0.0001$.

**(B)** Pairwise similarity of species-specific Kla sequence preferences. For each species, a 20 × 14 amino-acid-by-position log2-odds enrichment matrix was constructed from the 14 flanking positions within ±7 residues of the target lysine. Pairwise similarity was calculated using cosine similarity.

**(C)** Species-specific sequence-preference profiles. Sequence logos show amino-acid frequency differences between Kla and protein-matched background lysines within ±7 residues of the target lysine. Letter height and direction indicate the magnitude and sign of the frequency difference, respectively.

**(D)** Kla observations at confidently mapped orthologous lysine positions among human, mouse, and rat. The Venn diagram summarizes species-specific and shared Kla observations across 26,872 orthology-linked lysine positions.

**(E)** Same-site overlap of human Kla sites with lysine acetylation (Kac), succinylation (Ksucc), crotonylation (Kcr), and malonylation (Kmal). The UpSet plot shows the numbers of Kla sites annotated with each comparator acylation and their intersections.

**(F)** Distribution of human Kla sites by acylation multiplicity. Sites are grouped as currently Kla-only, two-acylation, three-acylation, or ≥4-acylation sites according to the total number of acylation types annotated at the same lysine position.

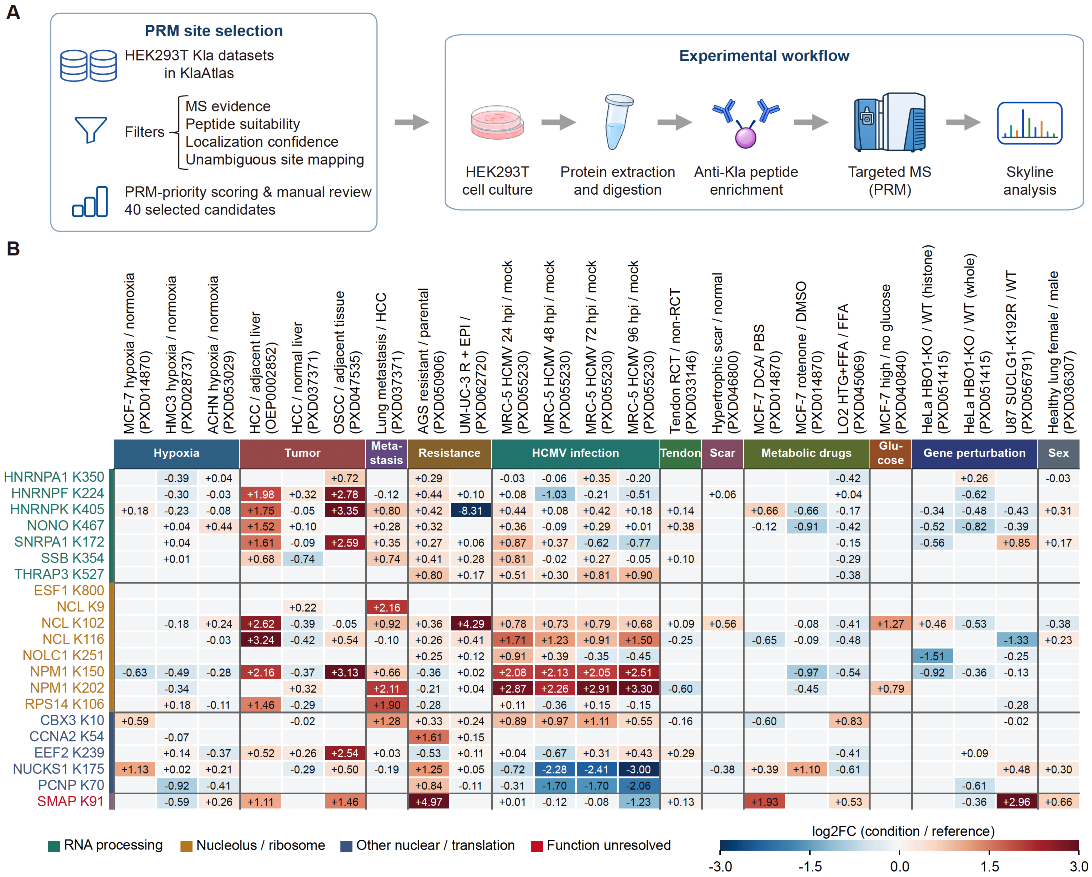



| | MCF-7 hypoxia / normoxia (PXD014870) | HMC3 hypoxia / normoxia (PXD028737) | ACHN hypoxia / normoxia (PXD053029) | HCC / adjacent liver (OEP0002852) | HCC / normal liver (PXD037371) | OSCC / adjacent tissue (PXD047535) | Lung metastasis / HCC (PXD037371) | AGS resistant / parental (PXD050906) | UM-UC-3 R + EPI / (PXD062720) |
|---|---|---|---|---|---|---|---|---|---|
| | **Hypoxia** | | | **Tumor** | | | **Metastasis** | **Resistance** | |
| HNRNPA1 K350 | | -0.39 | +0.04 | | | +0.72 | | +0.29 | |
| HNRNPF K224 | | -0.30 | -0.03 | +1.98 | +0.32 | +2.78 | -0.12 | +0.44 | +0.10 |
| HNRNPK K405 | +0.18 | -0.23 | -0.08 | +1.75 | -0.05 | +3.35 | +0.80 | +0.42 | -8.31 |
| NONO K467 | | +0.04 | +0.44 | +1.52 | +0.10 | | +0.28 | +0.32 | |
| SNRPA1 K172 | | +0.04 | | +1.61 | -0.09 | +2.59 | +0.35 | +0.27 | +0.06 |
| SSB K354 | | +0.01 | | +0.68 | -0.74 | | +0.74 | +0.41 | +0.28 |
| THRAP3 K527 | | | | | | | | +0.80 | +0.17 |
| ESF1 K800 | | | | | | | | | |
| NCL K9 | | | | | +0.22 | | +2.16 | | |
| NCL K102 | | -0.18 | +0.24 | +2.62 | -0.39 | -0.05 | +0.92 | +0.36 | +4.29 |
| NCL K116 | | | -0.03 | +3.24 | -0.42 | +0.54 | -0.10 | +0.26 | +0.41 |
| NOLC1 K251 | | | | | | | | +0.25 | +0.12 |
| NPM1 K150 | -0.63 | -0.49 | -0.28 | +2.16 | -0.37 | +3.13 | +0.66 | -0.36 | +0.02 |
| NPM1 K202 | | -0.34 | | | +0.32 | | +2.11 | -0.21 | +0.04 |
| RPS14 K106 | | +0.18 | -0.11 | +1.46 | -0.29 | | +1.90 | -0.28 | |
| CBX3 K10 | +0.59 | | | | -0.02 | | +1.28 | +0.33 | +0.24 |
| CCNA2 K54 | | -0.07 | | | | | | +1.61 | +0.15 |
| EEF2 K239 | | +0.14 | -0.37 | +0.52 | +0.26 | +2.54 | +0.03 | -0.53 | +0.11 |
| NUCKS1 K175 | +1.13 | +0.02 | +0.21 | | -0.29 | +0.50 | -0.19 | +1.25 | +0.05 |
| PCNP K70 | | -0.92 | -0.41 | | | | | +0.84 | -0.11 |
| SMAP K91 | | -0.59 | +0.26 | +1.11 | | +1.46 | | +4.97 | |

| | MRC-5 HCMV 24 hpi / mock (PXD055230) | MRC-5 HCMV 48 hpi / mock (PXD055230) | MRC-5 HCMV 72 hpi / mock (PXD055230) | MRC-5 HCMV 96 hpi / mock (PXD055230) | Tendon RCT / non-RCT (PXD033146) | Hypertrophic scar / normal (PXD046800) | MCF-7 DCA/ PBS (PXD014870) | MCF-7 rotenone / DMSO (PXD014870) | LO2 HTG+FFA / FFA (PXD045069) | MCF-7 high / no glucose (PXD040840) | HeLa HBO1-KO / WT (histone) (PXD051415) | HeLa HBO1-KO / WT (whole) (PXD051415) | U87 SUCLG1-K192R / WT (PXD056791) | Healthy lung female / male (PXD036307) |
|---|---|---|---|---|---|---|---|---|---|---|---|---|---|---|
| | **HCMV infection** | | | | **Tendon** | **Scar** | **Metabolic drugs** | | | **Glucose** | **Gene perturbation** | | | **Sex** |
| HNRNPA1 K350 | -0.03 | -0.06 | +0.35 | -0.20 | | | | | -0.42 | | | +0.26 | | -0.03 |
| HNRNPF K224 | +0.08 | -1.03 | -0.21 | -0.51 | | +0.06 | | | +0.04 | | | -0.62 | | |
| HNRNPK K405 | +0.44 | +0.08 | +0.42 | +0.18 | +0.14 | | +0.66 | -0.66 | -0.17 | | -0.34 | -0.48 | -0.43 | +0.31 |
| NONO K467 | +0.36 | -0.09 | +0.29 | +0.01 | +0.38 | | -0.12 | -0.91 | -0.42 | | -0.52 | -0.82 | -0.39 | |
| SNRPA1 K172 | +0.87 | +0.37 | -0.62 | -0.77 | | | | | -0.15 | | -0.56 | | +0.85 | +0.17 |
| SSB K354 | +0.81 | -0.02 | +0.27 | -0.05 | +0.10 | | | | -0.29 | | | | | |
| THRAP3 K527 | +0.51 | +0.30 | +0.81 | +0.90 | | | | | -0.38 | | | | | |
| ESF1 K800 | | | | | | | | | | | | | | |
| NCL K9 | | | | | | | | | | | | | | |
| NCL K102 | +0.78 | +0.73 | +0.79 | +0.68 | +0.09 | +0.56 | | -0.08 | -0.41 | +1.27 | +0.46 | -0.53 | | -0.38 |
| NCL K116 | +1.71 | +1.23 | +0.91 | +1.50 | -0.25 | | -0.65 | -0.09 | -0.48 | | | | -1.33 | +0.23 |
| NOLC1 K251 | +0.91 | +0.39 | -0.35 | -0.45 | | | | | | | -1.51 | | -0.25 | |
| NPM1 K150 | +2.08 | +2.13 | +2.05 | +2.51 | | | | -0.97 | -0.54 | | -0.92 | -0.36 | -0.13 | |
| NPM1 K202 | +2.87 | +2.26 | +2.91 | +3.30 | -0.60 | | | -0.45 | | +0.79 | | | | |
| RPS14 K106 | +0.11 | -0.36 | +0.15 | -0.15 | | | | | | | | | -0.28 | |
| CBX3 K10 | +0.89 | +0.97 | +1.11 | +0.55 | -0.16 | | -0.60 | | +0.83 | | | | -0.02 | |
| CCNA2 K54 | | | | | | | | | | | | | | |
| EEF2 K239 | +0.04 | -0.67 | +0.31 | +0.43 | +0.29 | | | | -0.41 | | | +0.09 | | |
| NUCKS1 K175 | -0.72 | -2.28 | -2.41 | -3.00 | | -0.38 | +0.39 | +1.10 | -0.61 | | | | +0.48 | +0.30 |
| PCNP K70 | -0.31 | -1.70 | -1.70 | -2.06 | | | | | | | | -0.61 | | |
| SMAP K91 | +0.01 | -0.12 | -0.08 | -1.23 | +0.13 | | +1.93 | | +0.53 | | | -0.36 | +2.96 | +0.66 |

**Supplementary Fig. S3. PRM candidate selection and biological-context profiles of PRM-supported KlaAtlas sites. (Related to Figure 3).**

**(A)** Workflow for PRM candidate selection and targeted analysis. Candidate sites were selected from HEK293T Kla datasets in KlaAtlas based on MS evidence, peptide suitability, localization confidence, and unambiguous site mapping, followed by PRM-priority scoring and manual review. The experimental workflow included HEK293T cell culture, protein extraction and digestion, anti-Kla peptide enrichment, PRM acquisition, and Skyline analysis.

**(B)** Biological-context profiles of the 21 PRM-supported sites across 23 comparisons from 16 human Kla datasets. Rows represent PRM-supported Kla sites, and columns represent published biological comparisons involving hypoxia, tumor-related conditions, metastasis, drug resistance, HCMV infection, tendon and scar samples, metabolic perturbations, gene perturbations, and sex-related comparisons. Cell values indicate log2 fold change between the indicated condition and reference. Row-label colors denote broad functional categories. Blank cells indicate that no quantitative value was available for the corresponding site and comparison.

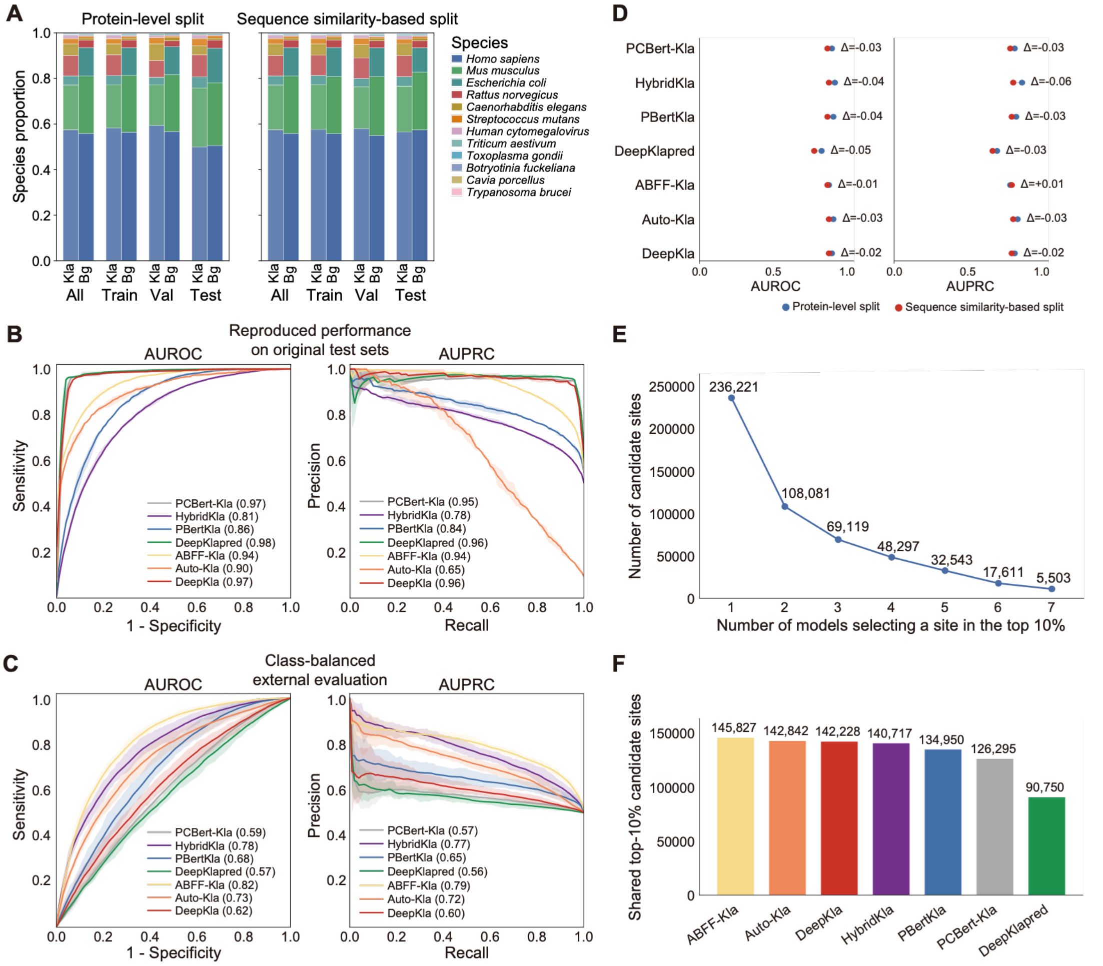



**Supplementary Fig. S4. Additional benchmark analyses and candidate-site overlap. (Related to Figure 4).**

**(A)** Species composition of positive Kla (Kla) and background (Bg) samples in the complete dataset and in the training, validation, and test subsets under the protein-level and sequence similarity-based splits.

**(B)** Reproduced performance of the seven predictors on their corresponding original test sets. ROC and precision–recall curves show locally reproduced model performance. Values in parentheses indicate AUROC or AUPRC.

**(C)** Class-balanced external evaluation restricted to held-out KlaAtlas positive sites not represented in the published predictor training datasets. The remaining positive sites were combined with equal numbers of background lysines sampled from the same held-out partition. Ten independently sampled evaluation sets were generated, and each was evaluated using three model seeds. Performance was summarized across the resulting 30 evaluations.

**(D)** Comparison of KlaAtlas-retrained models under the protein-level and sequence similarity-based splits. Δ represents sequence similarity-based performance minus protein-level performance. Values show mean performance across three random-seed runs.

**(E)** Distribution of the union of top-10% candidate sites according to the number of predictors selecting each site. Reidentified KlaAtlas sites were excluded before ranking.

**(F)** Number of top-10% candidate sites from each predictor that were also selected by at least one of the other six models.

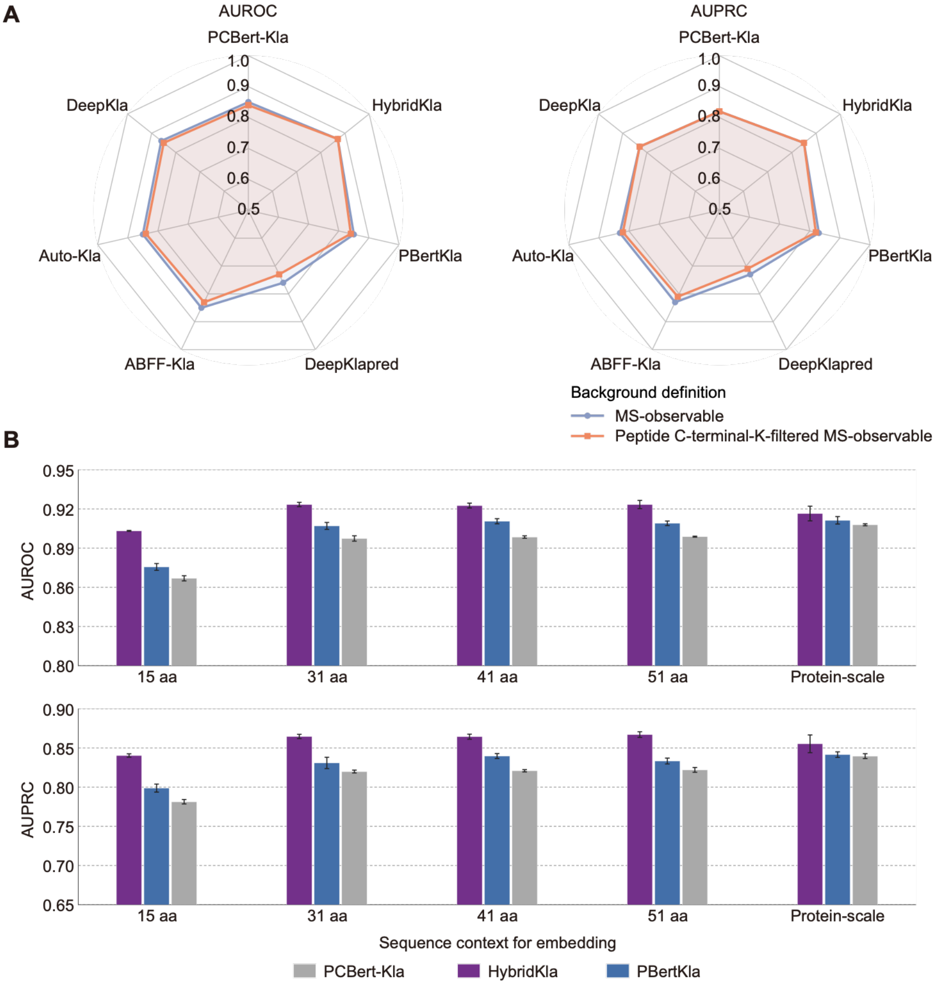



**Supplementary Fig. S5. Sensitivity to peptide C-terminal lysines and protein-scale sequence context. (Related to Figure 5).**

**(A)** Effect of removing peptide C-terminal lysines from the MS-observable background pool. Radar plots compare AUROC and AUPRC obtained with the original MS-observable background and the peptide C-terminal-K-filtered background. Values represent mean performance across 10 independently sampled background sets evaluated using one fixed model seed.

**(B)** Comparison of local and protein-scale sequence representations for PCBert-Kla, HybridKla, and PBertKla. Target-lysine embeddings were generated from 15-, 31-, 41-, and 51-aa sequence contexts and from protein-scale inputs. Protein sequences of up to 1,022 residues were used in full. For longer proteins, a contiguous 1,022-residue segment containing the target lysine was used. Upper and lower panels show AUROC and AUPRC, respectively. Bars and error bars indicate mean and standard deviation across three random-seed runs.

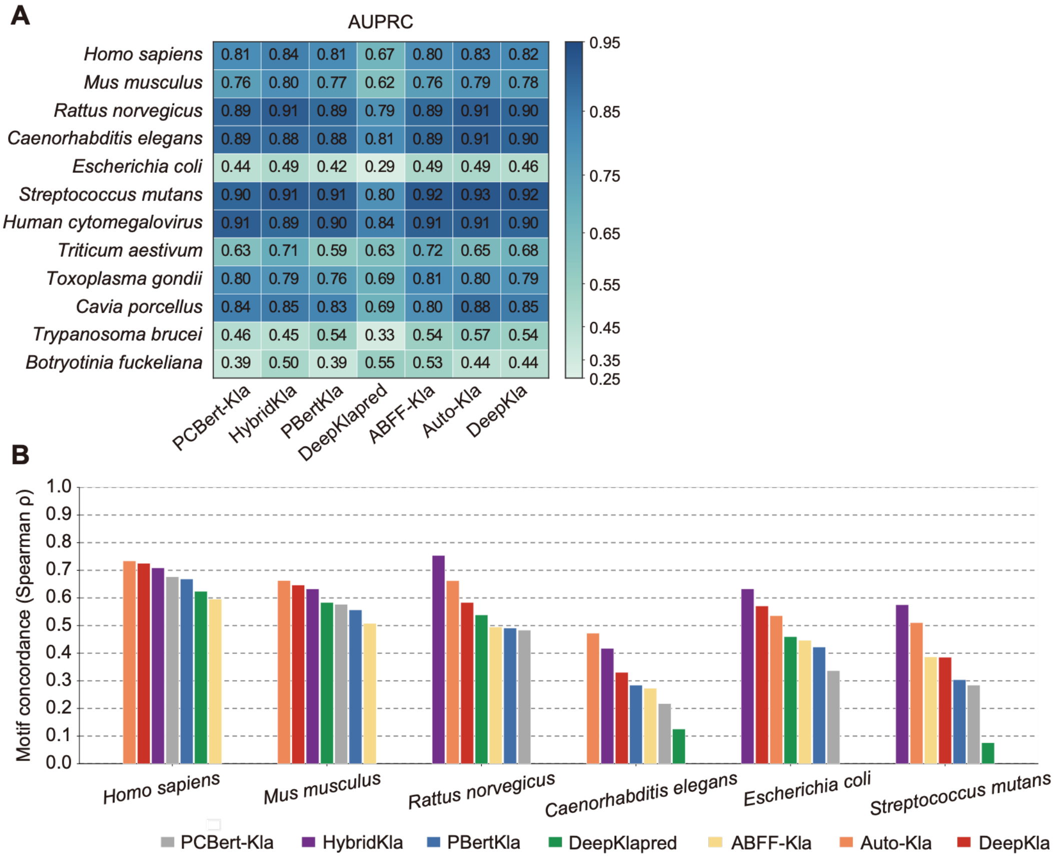


**Supplementary Fig. S6. Conventional cross-species AUPRC and species-specific motif concordance. (Related to Figure 6).**

**(A)** Conventional AUPRC of human-trained models evaluated across species using the observed class prevalence of each dataset. Values complement the prevalence-standardized AUPRC shown in Figure 6A and represent mean performance across three random-seed runs.

**(B)** Concordance between model-derived and experimentally observed Kla sequence preferences after species-specific training. Bars show Spearman correlations between model-specific attribution matrices and experimental amino-acid frequency-difference matrices for the six species used in species-specific training.

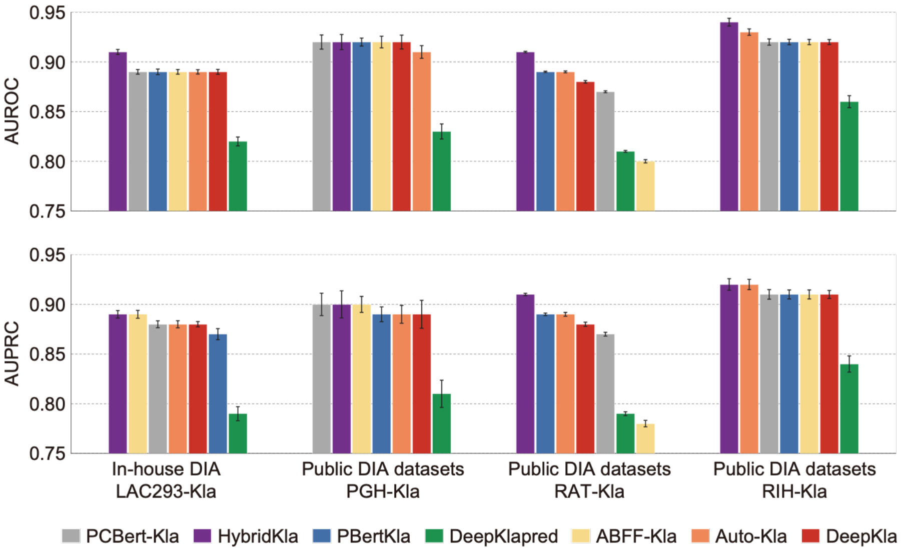



**Supplementary Fig. S7. Performance of KlaAtlas-trained predictors on independent DIA lactylome datasets.**

Finalized KlaAtlas-trained models were evaluated on four independent DIA lactylome datasets: the in-house LAC293-Kla dataset and the published PGH-Kla, RAT-Kla, and RIH-Kla datasets. For each dataset, Kla sites overlapping with positive KlaAtlas sites were excluded before evaluation, and the remaining DIA Kla sites were used as the fixed positive set. An equal number of background lysines were independently sampled 10 times from the KlaAtlas MS-observable background pool after removal of Kla sites identified in the corresponding DIA dataset. Upper and lower panels show AUROC and AUPRC, respectively. Bars and error bars indicate mean and standard deviation across the 10 background samples evaluated using one fixed model seed.

### Supplementary Tables

**Table S1.** Public lactylation-enriched MS/MS datasets and MaxQuant reanalysis results.

**Table S2.** Functional modules of enriched Gene Ontology biological processes among human KlaAtlas proteins.

**Table S3.** Orthologous Kla-site mapping and MS observability across species and tissue/sample contexts.

**Table S4.** Same-site overlap between human KlaAtlas sites and other lysine acylations.

**Table S5.** PRM candidate selection, supporting evidence, and targeted PRM outcomes.

**Table S6.** Benchmark definitions, sample composition, and model performance.

**Table S7.** Model implementation details and hyperparameters for the evaluated Kla site predictors.
